# Feedforward alignment as a common wiring principle in artificial and biological networks

**DOI:** 10.64898/2026.12.23.776257

**Authors:** Lihao Guo, Arvind Kumar, Tomoki Fukai

**Author notes:** Corresponding authors. (Arvind Kumar), (Tomoki Fukai).

## Abstract

Connectivity analyses typically explain global neural dynamics rather than how circuits compute or learn. Because multi-stage computation requires coherent signal propagation, circuits must coordinate each neuron’s inputs and outputs. Here we show that trained artificial networks and biological connectomes share a common feature, i.e., *feedforward alignment*, wherein neurons with strong inputs have strong outputs (first-order) and neuron pairs with similar inputs have similar outputs (second-order). In multilayer perceptrons, credit assignment reliably builds this alignment in the neuron basis, where nonlinearities tie performance to neuron-level rather than basis-invariant alignment. Crucially, pre-configuring deep nonlinear networks with pairwise alignment prevents depth-dependent learning slowdowns. Biological connectomes of *C. elegans*, adult *Drosophila*, and mouse visual cortex already exhibit such feedforward alignment, presumably shaped by spatial organization and developmental processes. Thus, our findings reveal a connectivity structure shared by both trained artificial networks and static connectomes of biological networks.

## Introduction

A central goal in neuroscience is to understand how the connectivity structure of neural networks shapes the function they perform. In practice, this raises a key question: which specific features of a network’s wiring determine what it computes? To address this, connectivity analyses often combine graph-theoretic measures [1, 2] with dynamical theories of biological neural networks to identify structural features that govern population activity [3, 4], such as degree distributions [5, 6], shared connectivity [7, 8], eigenvalue spectra [9, 10], excitation–inhibition balance [11], and microcircuit motifs [6, 12].

However, although collective dynamics provide a substrate for computation and learning, explaining a network’s dynamical regime falls short of linking its structure to its function. A single regime, such as asynchronous irregular activity, can support widely different computations; conversely, the structural features that set global dynamics need not be those that support specific computations or learning. Uncovering the structural correlates of function therefore calls for new measures, informed either biologically by how neural circuits develop in the brain or computationally by artificial neural networks (ANNs) trained on specific tasks. Where in a wiring diagram should we look for structural signatures of function?

A prerequisite for any neural computation is that activity propagate reliably across modules (or across layers in an ANN) [13]. In biological neural networks, each neuron integrates thousands of dendritic inputs and distributes its output across thousands of axonal targets, whereas connections between a neuron pair typically consist of only a few synapses. Therefore, regulating signal flow depends less on individual synapses than on coordinating the incoming and outgoing connections across neurons. This raises two questions: (1) Does a neuron with strong overall inputs also have strong overall outputs—that is, are overall input and output strengths correlated across neurons (*first-order alignment*)? (2) Do pairs of neurons with similar inputs also have similar outputs—that is, are input and output similarities correlated across neuron pairs (*second-order alignment*)?

In machine learning, first-order alignment has been described as *synaptic neural balancing*, which can arise through regularized learning or local, homeostasis-like balancing operations [14, 15]. Moreover, synaptic neural balancing before or during training can speed up learning and improve performance, especially when training data are limited [16]. A biological counterpart of first-order alignment has been recently observed: across intrinsic neurons in the adult *Drosophila* connectome, Lin *et al*. [2] found a strong positive correlation between in-degree and out-degree (Pearson *R* = 0.76, *P <* 0.001; although described as ‘not highly correlated’, this value indicates substantial alignment). By contrast, the second question of whether neuron pairs with similar inputs also have similar outputs has not been systematically addressed. Addressing this question is essential, because first-order alignment alone does not answer whether or how input–output alignment contributes to emergent functional properties at the network level.

Here, we investigate the relationship between input and output similarity that emerges in trained ANNs. Across diverse settings, we show that gradient-based learning systematically drives both first- and second-order alignments, collectively termed *feedforward alignment*, in multilayer perceptrons (MLPs) via the error-propagation pathway. We also found second-order alignment in pretrained deep convolutional neural networks (CNNs). Next we show that initializing deep nonlinear networks with second-order alignment improves learning speed across network depths, linking input–output connectivity coordination directly to signal routing and learning efficiency.

Finally, and most importantly, we reveal first- and second-order input–output alignments in empirically measured connectomes of *C. elegans* [17], the adult *Drosophila* brain [18, 19], and a cubic-millimeter volume of mouse visual cortex [20]. Intriguingly, biological connectomes across species exhibit similar alignment organizations, suggesting that nervous systems—whether shaped by anatomical geometry, development, or plasticity—may follow the alignment principle for efficient signal flow and learning.

## Results

To understand how learning shapes the connectivity structure (Fig. 1a), in particular the coordination between input and output connectivity, we began with a controlled artificial system and trained MLPs using backpropagation to classify MNIST digits (Fig. 2a; see Training MLP). Because weight changes during training were jointly determined by the data, learning rule, and loss function, the resulting connectivity structure directly reflected how the network adapted to minimize output error. We tracked the incoming and outgoing connections of hidden neurons throughout training in MLPs, and dissected the mechanisms and functional consequences of the emergent alignment. Later, we applied the same measurements to biological connectomes to verify theoretical predictions.

**Figure 1:**
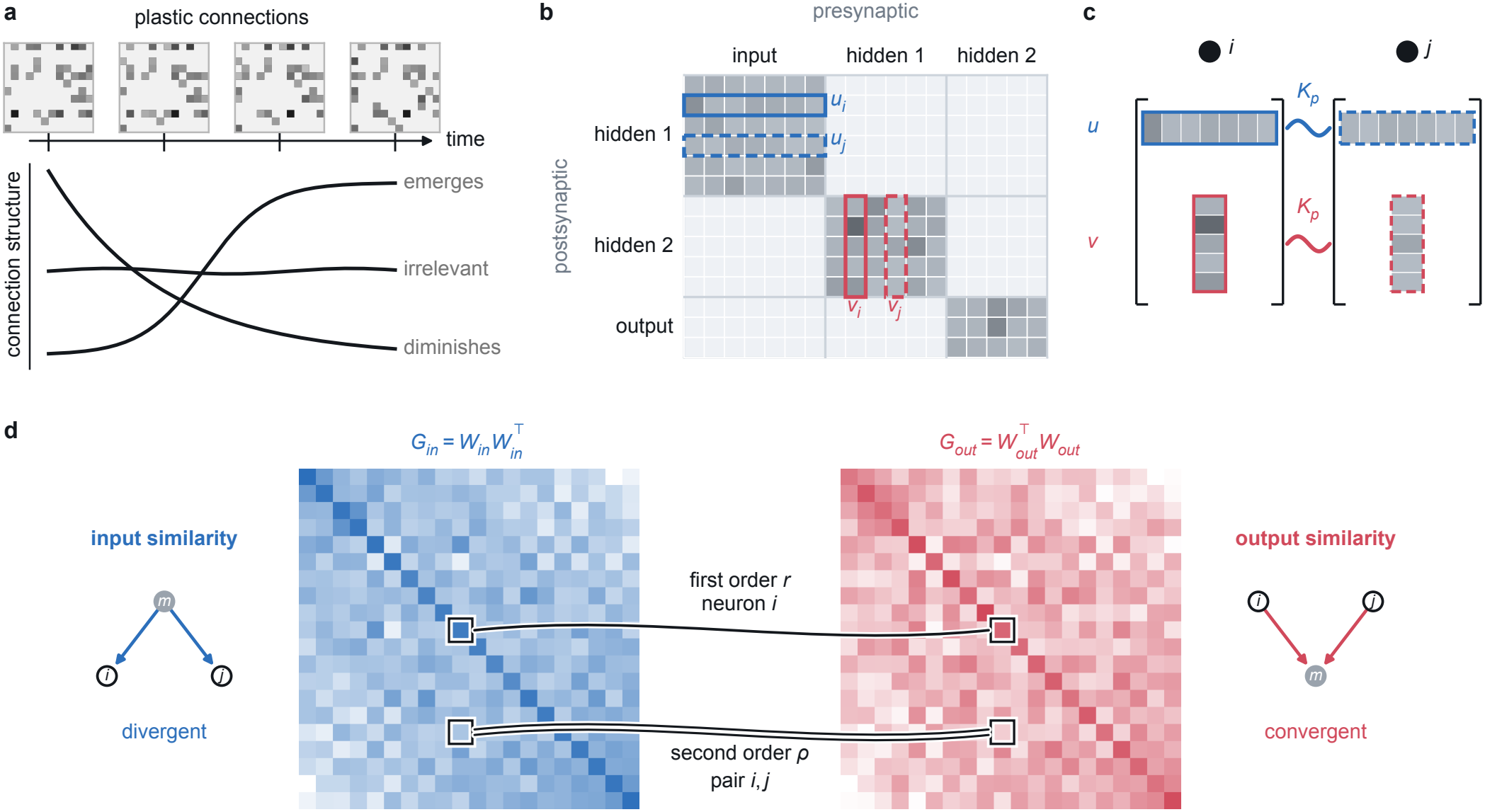
Learning and connection structure. **a**. The connection matrix is a function of time due to the plastic changes. A certain connection structure could emerge, diminish, or remain unchanged due to learning. **b**. Illustration of the connection matrix of a feedforward network. Two neurons in hidden layer 1 are highlighted by their corresponding incoming and outgoing connections (solid and dashed rectangles). **c**. The identity vectors of two example neurons in **b**. It illustrates the pairwise relation between incoming and outgoing connections (blue and red *K*_*p*_). **d**. Illustration of first-order (diagonal elements) and second-order (off-diagonal elements) alignment between input similarity (*G*_in_) and output similarity (*G*_out_) of a group of neurons. Input and output similarities correspond to divergent and convergent motifs, respectively.

**Figure 2:**
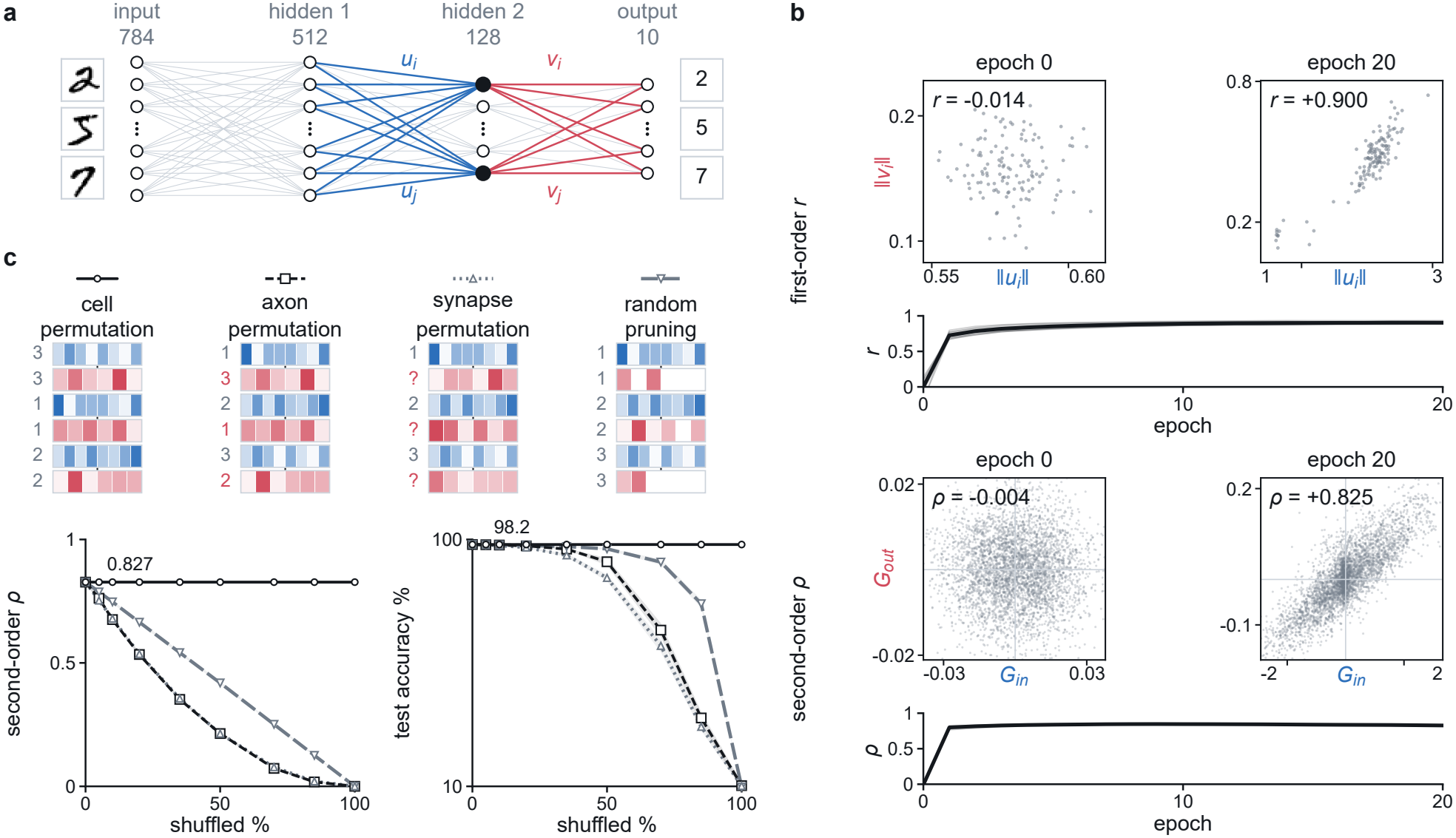
Feedforward alignment emerges from learning in MLP. **a**. MLP structure and MNIST task. **b**. Upper: scatter plots show first-order alignment for hidden layer 2 (128 units) before training (random initialization) and after training for one seed. Line plot shows how *r* changes with training (10 seeds; mean± s.d.). Lower: same arrangement but for second-order alignment. **c**. Shuffle tests on the feedforward alignment of hidden layer 2 (10 seeds; mean ±s.d.). Upper: from left to right, cell permutation, axon permutation, (axonal) synapse permutation, and (axonal synapse) random pruning. Lower: left is the second-order alignment across levels of shuffling, and right is the test accuracy.

For a hidden layer of MLP, *W*_in_ and *W*_out_ are *d*_*h*_ × *d*_in_-dimensional incoming and *d*_out_ × *d*_*h*_-dimensional outgoing connection matrices, respectively (Fig. 1b, Fig. 2a). A neuron in the layer is identified by its inputs (*u*_*i*_) and outputs (*v*_*i*_). We compare the identities of a neuron pair regarding the similarity of incoming and outgoing connections. We can represent the similarity by using the Gram matrix, which has inner products as its elements (Fig. 1d):

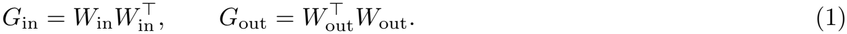

In a more general form, the similarity can be described as a kernel function (Fig. 1c). For instance, define *K*_*p*_(*x, y*) = ∑_*k*_ sgn(*x*_*k*_*y*_*k*_)|*x*_*k*_|^*p/*2^|*y*_*k*_|^*p/*2^, then the inner product is a special case with *p* = 2. In turn, the diagonal elements of similarity matrices (Eq. 1) are the *p*-th power of *L*_*p*_ norm as in synaptic neural balancing [15].

By comparing the similarity matrices (Eq. 1), we quantified to what extent outgoing connections can be predicted by their incoming connections. To this end, we defined first-order alignment as

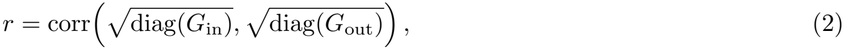

where corr is the Pearson correlation and diag(·) extracts the diagonal entries. The first-order alignment captures the synaptic neural balancing [15]. Similarly, we defined the second-order alignment that captures to what extent input similarity predicts output similarity:

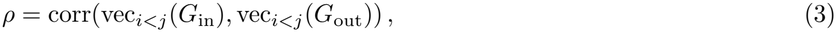

where vec_*i<j*_(·) extracts the strictly upper-triangular entries of a matrix, counting each neuron pair once. As *r* and *ρ* relate each neuron’s inputs to its outputs, we refer to these two alignments as *feedforward alignments*.

### Emergence of feedforward alignment in MLP

At initialization, all MLP weights were drawn independently from a uniform distribution, so no feedforward alignment was present (Fig. 2b, epoch 0). As we trained the MLP to classify MNIST digits (see Training MLP), both first- and second-order alignments increased rapidly in hidden layer 2 and remained high throughout training (Fig. 2b). Feedforward alignment was weaker in hidden layer 1 but followed a similar trend (Fig. S1).

A prior study reported an enrichment of four-node diamond motifs (*x*→ *i*→ *y, x* →*j*→ *y*, with *i < j*) in trained MLPs [21]. This is consistent with our results, because the inner product of off-diagonal input and output similarities equals the weighted sum of four-node diamond motifs (see Relation to four-node diamond motifs). Expressing alignment as a correlation turns discrete motif counts into a continuous geometric measure that applies across both artificial and biological networks. Taking advantage of this fact, we focus primarily on second-order alignment in following analyses.

To determine whether the emergent alignment reflected functionally relevant connectivity structure rather than a statistical artifact, we perturbed the trained connectivity in four ways (Fig. 2c; see Random test of alignment). As expected, cell permutation left feedforward alignment (*r* and *ρ*) and test accuracy unchanged. For all other perturbations, *ρ* decreased monotonically with the perturbation fraction (accompanied by reductions in first-order alignment *r*, the importance of which for learning and performance has been established previously [15, 16]). By contrast, test accuracy remained high at moderate perturbation levels before dropping sharply thereafter. This threshold behavior suggests a lower bound on second-order feedforward alignment needed to sustain classification performance.

### Error propagation induces feedforward alignments

To understand what caused the emergence of feedforward alignment (especially the second-order alignment), we examined how backpropagation updated the connections. For individual neurons, the plasticity rule takes the form Δ*w* ∝*hδ*, where *h* is the activation term and *δ* is the error term. For incoming connections (dendrite), *h* represents activations of the previous layer and *δ* represents somatic error. For outgoing connections (axon), *h* stands for somatic activation and *δ* for errors backpropagated from the next layer (Fig. 3a Left).

**Figure 3:**
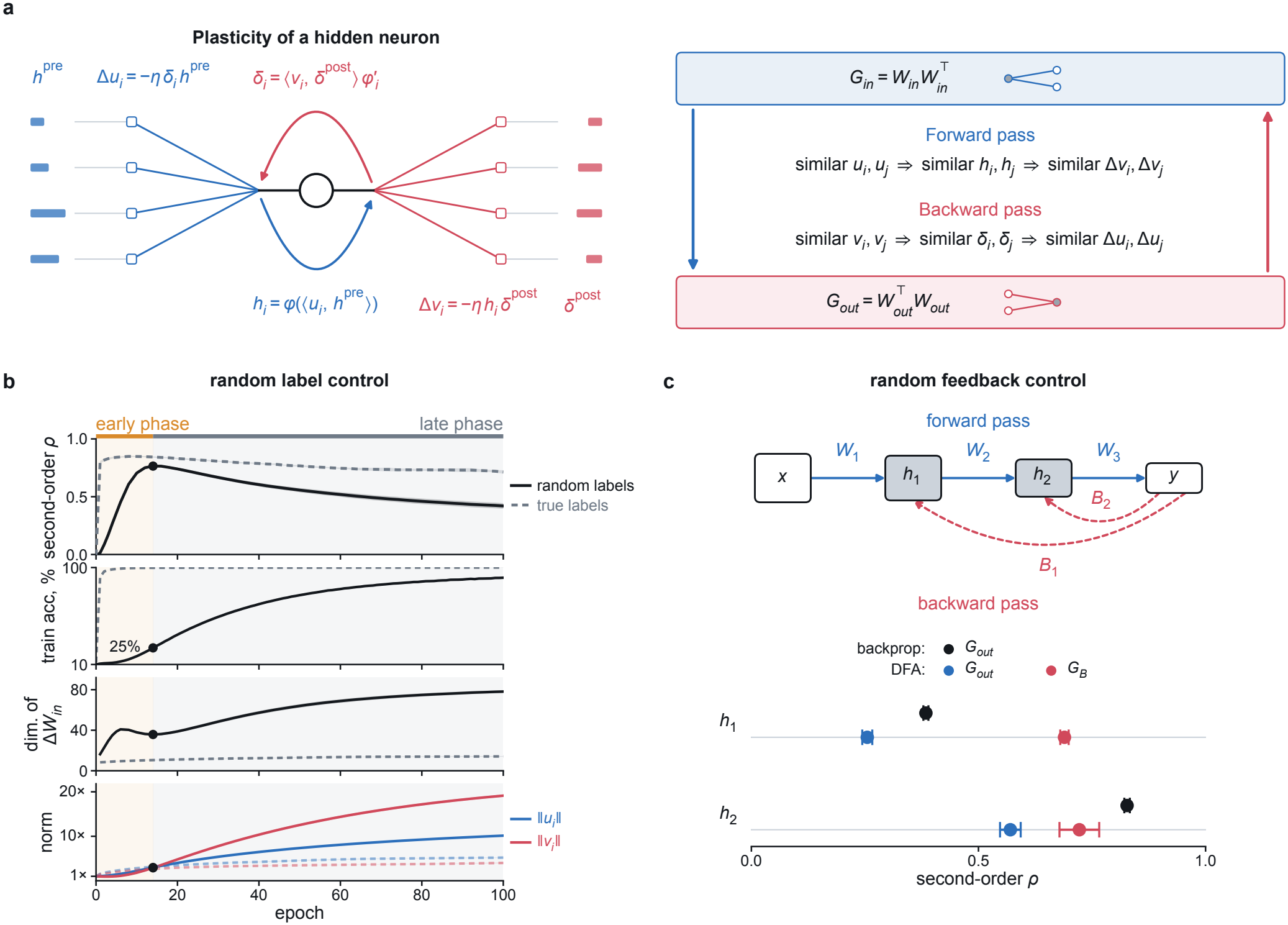
Plasticity mechanism of feedforward alignment. **a**. Left: the synaptic plasticity of a neuron under backpropagation. *h*^pre^ denotes activation vector of the previous layer; *δ*^post^ denotes error vector from the next layer; *h*_*i*_ and *δ*_*i*_ denote activation and error of the neuron; *η* denotes the learning rate. Right: input similarity induces correlated update of axon pairs, while output similarity induces correlated update of dendrite pairs. **b**. Two-phase learning dynamics of random label control. From top to bottom: feedforward alignment *ρ* against training epoch; training accuracy against training epoch; the effective dimension of incoming matrix update against training epoch; dendritic norm and axonal norm against training epoch. Solid line for random label control, and dashed line for true label (5 seeds; mean ±s.d. band). **c**. Upper diagram depicts the random feedback control where the backward pass uses fixed random projections. The lower shows the feedforward alignment *ρ* between input similarity and output similarity or feedback similarity for the two hidden layers (10 seeds; 20 epochs; mean ± s.d.).

For a pair of neurons in a hidden layer, similar forward connections would result in similar activations, thereby inducing correlated weight updates in the outgoing connections of the neurons (Fig. 3a Right). Likewise, neurons with similar backward connections 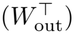 would receive similar errors and induce correlated weight updates in their incoming connections. When the weights are initialized to small values, these correlated weight updates will accumulate over the course of learning and eventually dominate the initial weight values (see Derivation of plasticity induced alignment). Since the forward and backward passes use mutually transposed connection matrices in backpropagation, they form a self-reinforcing loop to promote feedforward alignment even from random initialization.

### Credit assignment underlies the emergence of feedforward alignments

Below, we performed two control experiments to confirm that learning plays a major role in the emergence of feedforward alignments. In particular, we also examined whether feedforward alignments emerge only from error backpropagation or also from more biologically plausible plasticity rules, taking direct feedback alignment (DFA) as an example of the latter [22, 23].

#### Random label experiment

In the first control experiment, we randomly permuted the training labels. This removed any structure in the input–output mapping and turned the classification task into pure high-dimensional memorization [24], while preserving both the input distribution and network architecture. Feedforward alignment still emerged during training on random labels (Fig. 3b and Fig. S2). Notably, learning separated into two phases: *ρ* rose rapidly to a peak in the early phase while training accuracy and weight norms changed little, and then gradually declined in later epochs as weight norms and training accuracy grew. These two-phase dynamics parallel the silent-alignment effect in deep networks [25], in which early weight updates reorient the neural tangent kernel, a measure of how parameter gradients generalize across inputs, before weight norms grow rapidly to fit the training labels. Hidden layer 1 exhibited a similar trend, with weaker alignment and an earlier peak (Fig. S2).

The gradual decline of *ρ* in the late phase was tracked by the effective dimension of the weight update Δ*W*_in_ (see Control experiments for plasticity mechanism). Unlike true-label training, where this effective dimension remained low, under random labels it stayed near ∼ 40 during the early phase and then climbed steadily to ∼ 80 in the late phase (Fig. 3b). These increasingly high-dimensional updates to *W*_in_ diluted the strong alignment built during the early phase. Thus, feedforward alignment emerged even without structured input–output mappings, but the level of alignment was constrained by the task dimensionality.

#### Random feedback experiment

To further test how credit assignment drives feedforward alignment, we replaced error backpropagation with direct feedback alignment (DFA) [23], which projects the output error directly to each hidden layer through a fixed random matrix *B*_*ℓ*_ (Fig. 3c). We employed DFA here, as the error signal still needs to back-propagate across layers in the original FA, which replaces the transposed matrix in backpropagation with random feedback projections. Previous studies of FA [22] and DFA [23] demonstrated directional alignment within the downstream pathway, between forward weights (*W*_out_) and fixed feedback projections (*B*_*ℓ*_). Here we tested a distinct, cross-layer property: whether pairs of hidden neurons receiving similar error-feedback projections 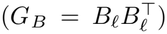 develop correspondingly similar upstream inputs (*G*_in_), and whether *G*_in_ therefore aligns more strongly with *G*_*B*_ than with *G*_out_.

As expected, second-order alignment with feedback (*G*_B_) was stronger than alignment with output (*G*_out_) in both hidden layers (Fig. 3c, bottom). In hidden layer 2, both alignments were weaker than under backpropagation. In hidden layer 1, however, alignment with feedback was substantially stronger than alignment under backpropagation, presumably reflecting the direct error projection from the output layer. Interestingly, the alignment trajectories across epochs differed between layers (Fig. S3): alignment in hidden layer 1 exhibited an early peak followed by a decline, whereas that in hidden layer 2 rose monotonically and saturated.

Under both backpropagation and direct random feedback, emergent alignment tracked the underlying credit-assignment pathway, indicating that input–output alignment is a general consequence of coordinated credit assignment through synaptic plasticity rather than exact weight transport inherent in backpropagation. A similar mechanism should also arise in predictive coding, where mismatches between top-down predictions and bottom-up responses provide local error signals (see Discussion).

### Relationship to mode alignment

Feedforward alignment (*r* and *ρ*) compares *G*_in_ and *G*_out_ elementwise, quantifying coordination between incoming and outgoing connections in the *neuron basis*. Alternatively, one can compare the eigenvectors of *G*_in_ and *G*_out_ (equivalently, the left singular vectors of *W*_in_ and right singular vectors of *W*_out_), which define input and output *connectivity modes* in the same hidden-neuron space, and quantify *mode alignment* using basis-invariant measures: kernel alignment (*KA*), normalized commutator (*J*), and subspace alignment (*S*_*k*_) (Table 1, Fig. 4c; see Alignment measurements for details).

**Table 1:**
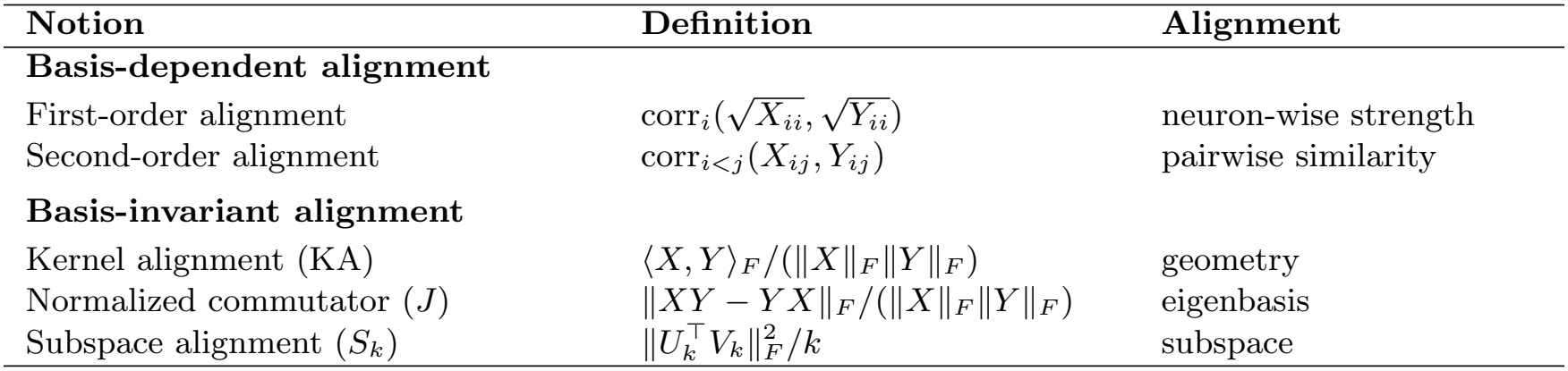
Alignment measurements. All read the same two operators, *X* = *G*_in_ and *Y* = *G*_out_.

| **Notion** | **Definition** | **Alignment** |
|---|---|---|
| **Basis-dependent alignment** |  |  |
| First-order alignment | $\mathrm{corr}_i(\sqrt{X_{ii}}, \sqrt{Y_{ii}})$ | neuron-wise strength |
| Second-order alignment | corr<sub>*i*<*j*</sub>(*X*<sub>*ij*</sub>, *Y*<sub>*ij*</sub>) | pairwise similarity |
| **Basis-invariant alignment** |  |  |
| Kernel alignment (KA) | ⟨*X*, *Y*⟩<sub>*F*</sub>/(‖*X*‖<sub>*F*</sub>‖*Y*‖<sub>*F*</sub>) | geometry |
| Normalized commutator (*J*) | ‖*XY* − *YX*‖<sub>*F*</sub>/(‖*X*‖<sub>*F*</sub>‖*Y*‖<sub>*F*</sub>) | eigenbasis |
| Subspace alignment (*S*<sub>*k*</sub>) | $\\|U_k^\top V_k\\|_F^2/k$ | subspace |

**Figure 4:**
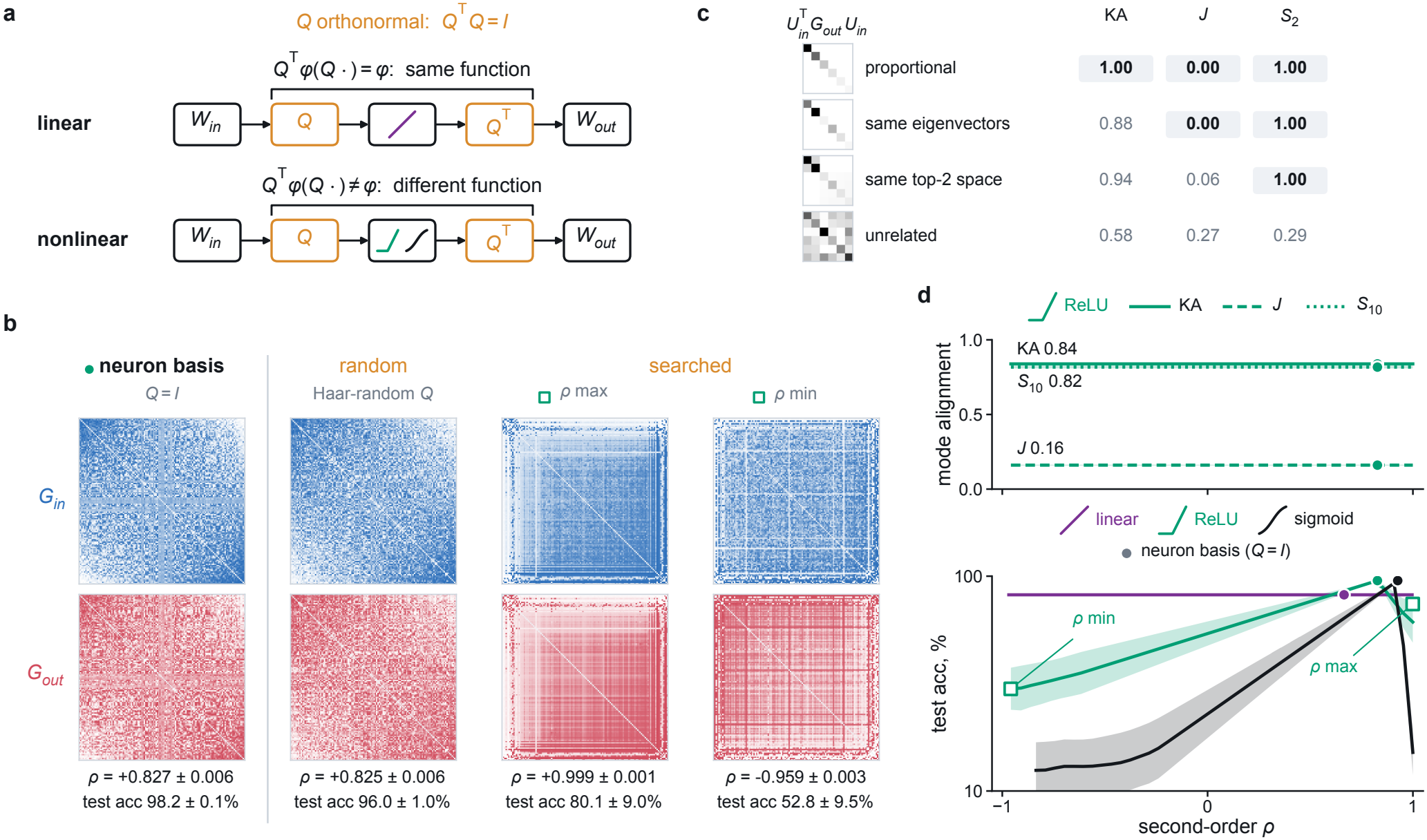
Basis-dependent and basis-invariant alignment. **a**. Illustration of a common change of basis for *W*_in_ and *W*_out_ with orthonormal *Q*. Upper for a linear system and lower for a nonlinear system, differing in the activation function. **b**. Left column is *G*_in_ and *G*_out_ in the original neuron basis after training as in Fig. 2, with diagonal elements removed. The level of second-order alignment *ρ* and test accuracy are labeled below (mean± s.d. for 10 seeds). Random column denotes a common basis change with a random Haar rotation. Searched columns denote a basis change with an optimized orthonormal *Q* either maximizing or minimizing *ρ*, corresponding to two points in **d. c**. Illustration of basis-invariant alignment listed in Table 1. Matrices denote the representation of *G*_out_ in the eigenbasis *U*_in_ of *G*_in_. **d**. Mode alignment (upper) and test accuracy (lower) versus second-order alignment *ρ* under common change of basis. Two squared points denote the searched columns in **b**.

Even without changing basis, feedforward alignment and mode alignment *KA* are linked. Writing *X* = *G*_in_ and *Y* = *G*_out_, and forming 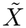 (and analogously 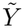) by separately mean-centering the diagonal entries 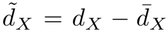 length *n*) and the off-diagonal entries (*õ*_*X*_ = *o*_*X*_ − *ō*_*X*_, length *n*(*n*− 1)), neuron-basis centered kernel alignment decomposes as

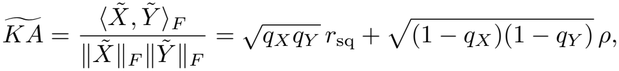

where 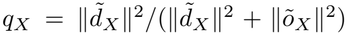 and 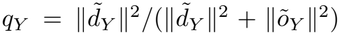 give the fraction of variance carried by the diagonals, and *r*_sq_ = corr(*d*_*X*_, *d*_*Y*_) is the squared-norm first-order alignment. Thus, 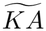 is a variance-weighted combination of first- and second-order alignments. In the special limit where *W*_in_ has orthogonal rows and *W*_out_ has orthogonal columns (*d*_*h*_ *≤* min(*d*_in_, *d*_out_)) with heterogeneous norms, off-diagonal similarities vanish (*q*_*X*_ = *q*_*Y*_ = 1) and all alignment resides on the diagonal, reminiscent of orthogonal initialization schemes that improve deep network trainability [26, 27]. In general non-orthogonal, non-sparse networks where neurons share pathways, the *n*(*n* − 1) off-diagonal entries carry most of the variance (*q*_*X*_, *q*_*Y*_ ≪ 1). Empirically, mean-centering barely alters kernel alignment in trained MLPs on MNIST 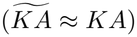, explaining why *ρ* and *KA* take nearly identical values (0.827 versus 0.839, mean across 10 seeds).

Given that *ρ* ≈*KA* in trained MLPs, why not characterize network structure using basis-invariant mode alignment alone? Unlike the one-sided shuffles in Fig. 2c, which destroy mode alignment alongside *ρ*, a coupled orthonormal change of hidden-layer basis,

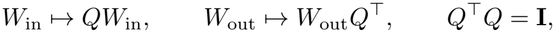

leaves all mode-alignment metrics (*KA, J*, and *S*_10_) strictly unchanged, while redistributing variance between the diagonal and off-diagonal entries of *G*_in_ and *G*_out_ so that *q*_*X*_, *q*_*Y*_, *r*_sq_, and *ρ* vary at fixed *KA* (Fig. 4a,b,d). In a linear network [26, 28], this basis rotation leaves the input–output mapping identical (Fig. 4a). In a nonlinear network, by contrast, elementwise activations do not commute with rotations (*Q*^⊤^*ϕ*(*Q*·) ≠ *ϕ*), so rotating the hidden basis alters the network’s function even though every mode-alignment measure remains constant.

To test whether the learned neuron basis is functionally privileged when mode alignment is held fixed, we applied orthonormal rotations *Q*, either Haar-random or optimized to maximize or minimize *ρ* (see Alignment measurements), to trained hidden layers (Fig. 4b,d; Fig. S4). Whereas linear networks preserved test accuracy across all *Q*, in nonlinear networks (ReLU and sigmoid) test accuracy peaked in the learned neuron basis (*Q* = **I**) and degraded as rotations drove *ρ* away from its trained value. The performance fell steeply as *ρ* decreased toward *ρ*_min_ and also declined when off-diagonal correlations were artificially over-concentrated toward *ρ*_max_, as rotating a trained layer disrupts the coordinate-wise nonlinear gating of its learned features (Fig. 4b,d; Fig. S4). Moreover, Haar-random rotations preserved *ρ* while slightly reducing accuracy (Fig. 4b, ‘random’), indicating that maintaining *ρ* is necessary rather than sufficient for full functional invariance under axis rotation. Together, these results show that while error propagation builds input–output mode coordination, pointwise nonlinearities anchor computation to the specific neuron basis in which learning occurs, making neuron-basis measures such as *ρ* essential for linking structure to function.

### Structural constraints

Having established that second-order alignment *ρ* links neuron-basis and mode-level coordination of incoming and outgoing connections, we next asked how network architecture constrains its emergence in MLPs (Fig. 5). Motivated by the role of input degree in shaping activation dimensionality under random connectivity [29], we first varied the number of incoming connections *M* per neuron in hidden layer 2. Emergent second-order alignment *ρ* grew with connection density (*M/*512) and saturated near *M/*512 = 0.5 (*M* = 256; Fig. 5a, top). Varying the layer widths *N*_1_ and *N*_2_ yielded a similar saturating dependence on the width ratio *N*_1_*/N*_2_: whether increasing *N*_1_ or decreasing *N*_2_, *ρ* rose across the transition from layer expansion (*N*_1_*/N*_2_ *<* 1) to moderate convergence (*N*_1_*/N*_2_ ≈ 2–8) before leveling off (and dipping slightly at *N*_1_*/N*_2_ = 32; Fig. 5a, bottom), even as task accuracy remained nearly unchanged across all architectures. Thus, sparse fan-in or expansive layer widths constrain second-order alignment, whereas moderate convergence suffices to saturate it.

**Figure 5:**
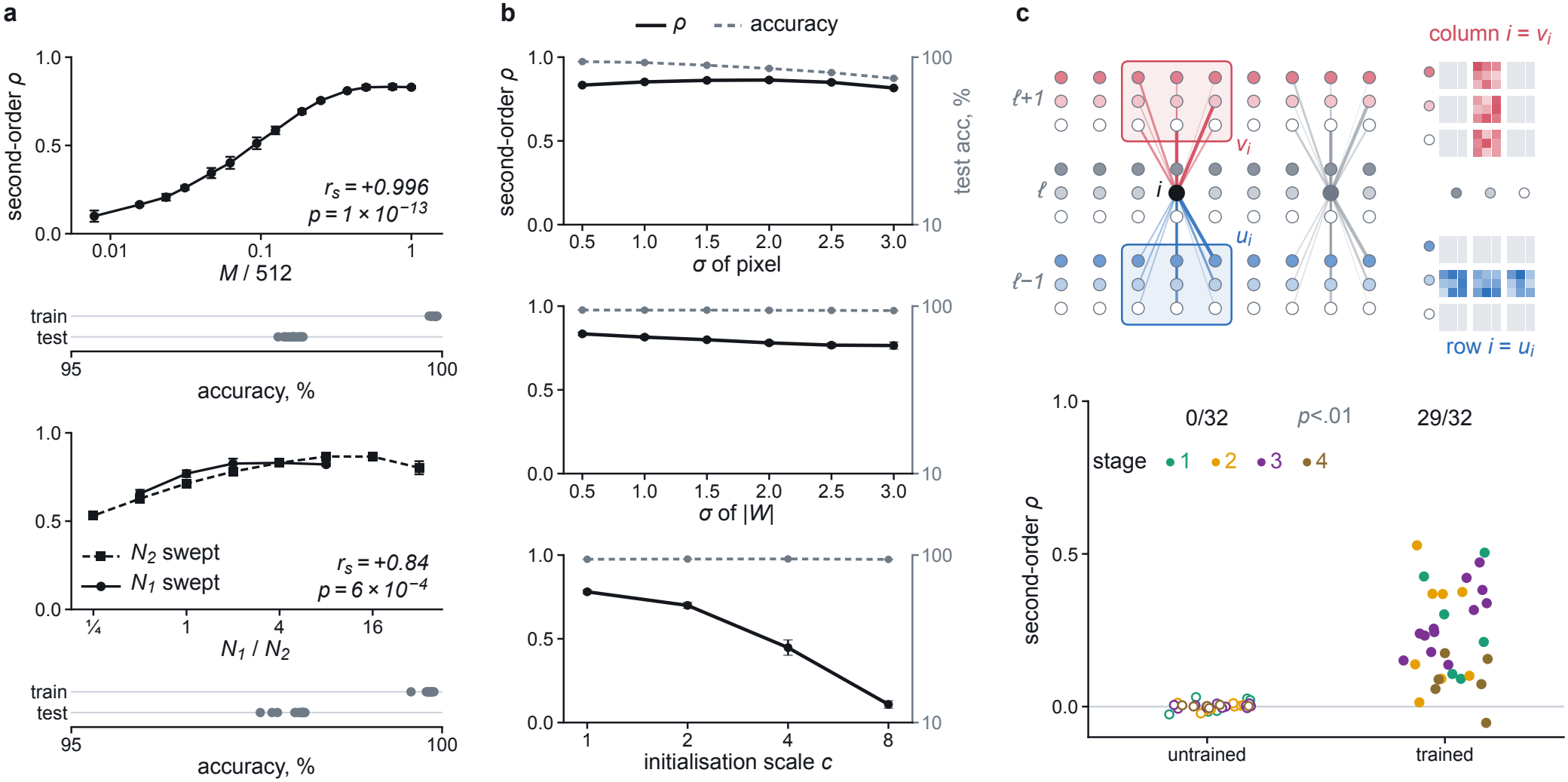
Structural constraints and extension to CNN. **a**. Upper: second-order alignment (mean ± s.d.) versus connection density *M/*512 to *h*_2_, with training and test accuracy attached below. *r*_*s*_ and *p* denote the Spearman correlation. Lower: same as **a** for the width ratio *N*_1_*/N*_2_. Solid line denotes keeping *N*_2_ = 128 and sweeping *N*_1_. Vice versa for dashed line with fixed *N*_1_ = 512. **b**. From upper to lower are second-order alignment versus the skewness (log-normal shape parameter *σ*) of pixel distribution, the skewness of initial weight magnitude distribution, and the scale of weight initialization (with *σ* = 2). All 5 seeds; mean ± s.d. Dashed test accuracy follows the right axis. **c**. Upper: illustration of convolutional kernels in a hidden layer. Convolution kernels on the right are flattened as incoming connections (blue) to and outgoing connections (red) from channel *i*. Color saturation denotes channels (features) in the corresponding layers. Lower: second-order alignment of ResNet-50 across 32 hidden channel populations. Color denotes blocks from distinct stages. *ρ* is significant when tested over the axon permutation null after Holm’s correction of *p*-value (see CNN structure). 29 out of 32 populations passed for trained, but none for untrained.

Because both neural firing rates and synaptic weights in biological circuits follow skewed, log-normal distributions [30, 31], we next tested how log-normal input and initial weight statistics affect emergent second-order alignment (Fig. 5b; see Structural constraints). Remapping pixel intensities of input images to skewed log-normal distributions barely affected *ρ*, although test accuracy decreased slightly (Fig. 5b, top). Similarly, drawing initial weights from skewed log-normal distributions while keeping their standard deviation fixed at the default scale left both *ρ* and test accuracy unchanged (Fig. 5b, middle). By contrast, the overall magnitude of the initial weights had a strong effect: multiplying all initial weights (at log-normal *σ* = 2) by an increasingly large scaling factor sharply reduced *ρ* while test accuracy remained high (Fig. 5b, bottom). At larger initialization scales, correlated weight updates could no longer override the random initial mismatch between incoming and outgoing connections (see Derivation of plasticity induced alignment), consistent with a shift from rich feature learning to the lazy regime [32].

### Feedforward alignments in CNNs

Analyses in the preceding sections have demonstrated that feedforward alignments emerge in MLPs that perform a relatively simple task. One might ask whether such alignments also arise in more complex and larger-scale neural networks performing more difficult tasks. To see this, we extended feedforward alignments to convolutional neural networks (CNNs; Fig. 5c). By flattening the input and output kernels of each hidden channel, we defined input and output similarity matrices on the unfolded weight matrices exactly as in MLPs (see CNN structure for details). The translation equivariance of convolution also offers a biologically natural interpretation: viewing each channel as a feature, its input kernel represents a neuron receiving feature- and location-dependent incoming connections from the previous layer (Fig. 5c, top), and symmetrically for its outgoing connections. Applying this channel-wise measure to ResNet-50 [33] trained on ImageNet [34], we found significant second-order alignment across 29 of 32 hidden channel populations, compared with none in untrained networks (Fig. 5c, bottom). Together with theoretical results showing that first-order channel balancing also arises in CNNs under gradient-based learning [14, 15], feedforward alignment is not restricted to shallow, fully connected MLPs, but extends to deep, large-scale convolutional architectures as well.

### Aligned initialization mitigates depth-dependent performance drop

We have shown that learning reliably generates feedforward alignment across architectures, raising the question of whether this coordination is merely a by-product of plasticity or actively facilitates learning. For first-order alignment, balanced initialization, setting the diagonal elements of *G*_in_ and *G*_out_ equal, accelerates convergence and improves final test accuracy [15]. Whether pairwise input–output coordination offers a comparable advantage, however, remains unclear. We therefore examined whether initializing the network with second-order alignment also improves learning in both shallow and deep neural networks (Fig. 6).

**Figure 6:**
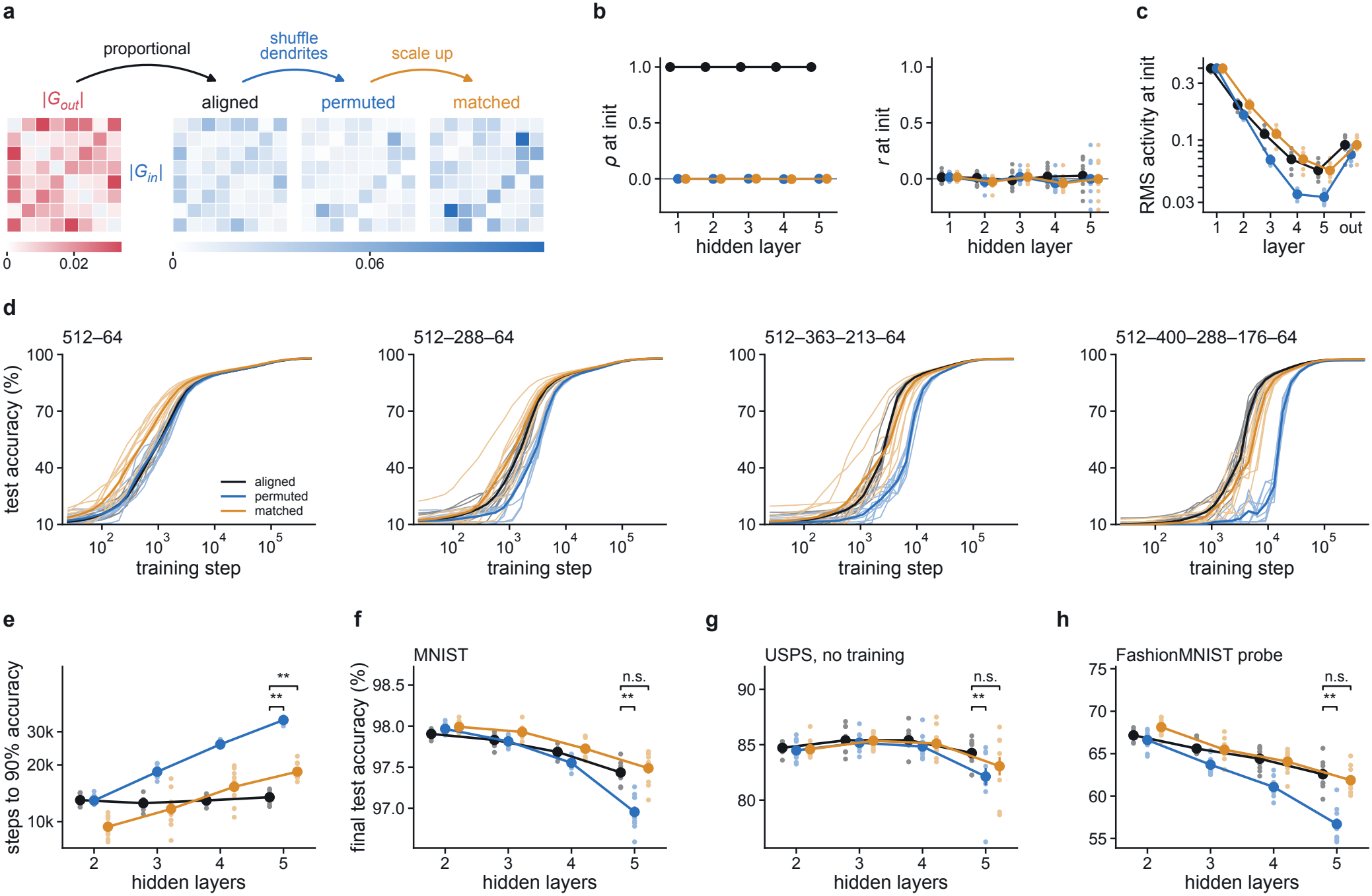
Effect of initialization with second-order alignment. **a**. Illustration of aligned initialization and controls. Red denotes the off-diagonal elements of output similarity matrix of a hidden layer. Blue denotes the input similarity matrix of aligned – input similarity matrix proportional to output similarity matrix, permuted – dendrite permutation of the aligned, and matched – scaling up of the permuted with activation level matched to the aligned. **b**. First-order and second-order alignment at initialization across layers for the 5-hidden-layer MLP. **c**. Activation level at initialization for the three cases in **a. d**. Test accuracy along training with different numbers of hidden layers (2,3,4,5 from left to right). Black, blue, and orange correspond to the three cases in **a**. Mean curve plus 10 random seeds with lighter colors. **e**. Number of training steps when reaching 90% test accuracy versus network depth. Mean (large dot) plus 10 random seeds (small dots). Two-sided Wilcoxon signed-rank tests (*p <* 0.01) on the 5-hidden-layer networks (aligned vs. permuted and aligned vs. matched; Holm-adjusted). Same setting for **e–h**, details in Second-order aligned initialization. **f**. Final test accuracy versus network depth. **g**. Test accuracy on USPS dataset without training for the trained networks in **d** versus network depth. **h**. Same as **g** but for FashionMNIST with training on a new output layer.

To isolate the effect of second-order alignment on learning, we initialized MLPs with *ρ* = 1 while keeping first-order alignment near zero (Fig. 6a,b; see Second-order aligned initialization), which we refer to as *aligned* initialization. For a fair comparison, we constructed a *permuted* control by randomly permuting neuron-wise incoming connections across neurons in each hidden layer after aligned initialization (Fig. 6a, permuted). Thus, the aligned and permuted settings contained the same incoming and outgoing connections but differed in their input–output pairings. Following Baldi et al. [15], we trained all networks with plain stochastic gradient descent (without momentum or weight decay) to exclude confounding optimizer effects.

In shallow networks, aligned initialization offered no advantage in learning speed over the permuted control (Fig. 6d,e, 2 hidden layers; black versus blue). In deeper networks, however, learning slowed progressively for the permuted control while learning speed remained nearly invariant to depth for aligned initialization (Fig. 6d,e). This behavior echoes the learning dynamics of deep linear networks, where compatible layer-wise singular directions (mode alignment) keep learning times bounded as depth increases [26]. Here, despite nonlinear ReLU activations and distinct initialization conditions, second-order alignment yielded a similar depth-resilient learning speed.

Examining hidden-layer activity in the initial states revealed that aligned initialization produced stronger activations across depth than the permuted control (Fig. 6c). To test whether faster learning arose simply from stronger activation magnitude, we constructed a *matched* control by applying layer-wise scaling factors to the permuted network to match the initial activation levels of aligned initialization (Fig. 6a,c, matched). Although matching activation levels substantially accelerated learning relative to the permuted control, training still slowed with increasing depth (Fig. 6d,e, orange).

In summary, aligned initialization mitigates performance degradation with increasing depth, a limitation closely tied to inefficient signal propagation [35, 36]. Final test accuracy declined more gradually with depth under aligned initialization than in the permuted control (Fig. 6f). Aligned initialization also improved generalization over the permuted control (black versus blue), yielding higher accuracy both on a similar dataset without additional training (USPS [37]; Fig. 6g) and on a distinct dataset with a newly trained readout layer (FashionMNIST [38]; Fig. 6h). In deep networks, the matched control recovered most of this accuracy gap, while its learning speed remained slower for deeper networks (Fig. 6e–h, 5-hidden-layer networks).

### Existence of feedforward alignment in connectomes

Our ANN results show that feedforward alignment both emerges during learning and promotes efficient signal propagation and faster learning across depth. Naturally, we asked whether biological neural networks exhibit similar input–output coordination. Since synapse-resolution connectivity cannot yet be tracked before, during, and after learning, we measured alignment in static wiring from publicly available connectomes, including *C. elegans* [17], adult *Drosophila* (FlyWire [18] and MaleCNS [19]), and mouse visual cortex (MICrONS [20]). Each dataset specifies whether a connection exists between any pair of neurons and identifies which neuron is pre- or postsynaptic. Because direct physiological synaptic efficacies are not measured in EM reconstructions, we focused primarily on the thresholded binary adjacency matrix:

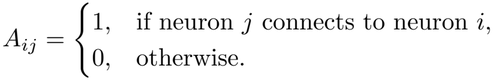

For each analyzed neuron population, the corresponding rows and columns of *A* define the input (*A*_in_) and output (*A*_out_) adjacency matrices used to compute similarity matrices and feedforward alignment.

For a fair comparison, we defined a null baseline for each measure while holding incoming connections (and thus the input similarity matrix) fixed for the alignment nulls (see Connectome analysis). For first-order alignment, we used *axon permutation* (as in Fig. 2c), which permutes entire outgoing connection vectors *across* neurons; this shuffles the diagonal elements of the output similarity matrix relative to the input similarity matrix, breaking first-order pairing between in-degree and out-degree. For second-order alignment, we instead used *within-neuron output rewiring*, which keeps each neuron’s outgoing weights attached to that neuron but randomly permutes their postsynaptic targets *within* each neuron individually (unlike global synapse permutation, which pools outgoing connections across all neurons). Output rewiring thus preserves every neuron’s in-degree, out-degree, and first-order alignment (the diagonals of both similarity matrices), while randomizing the off-diagonal elements of the output similarity matrix. Finally, for connection reciprocity, we used global synapse permutation (as in Fig. 2c) as the null baseline.

Across all connectomes, both reciprocity and first-order alignment significantly exceeded their null baselines (Fig. 7a). First-order alignment was particularly high in the two fly connectomes, FlyWire and MaleCNS. In the fly brain, incoming and outgoing synapses are not strictly segregated onto separate arbors [2, 39], so both the number of presynaptic sources and that of postsynaptic targets scale largely with overall neurite size. By comparison, first-order alignment was much weaker in mouse visual cortex (MICrONS), where inputs and outputs are segregated into distinct dendritic and axonal arbors. A neuron with a large dendrite does not necessarily have a large axon.

**Figure 7:**
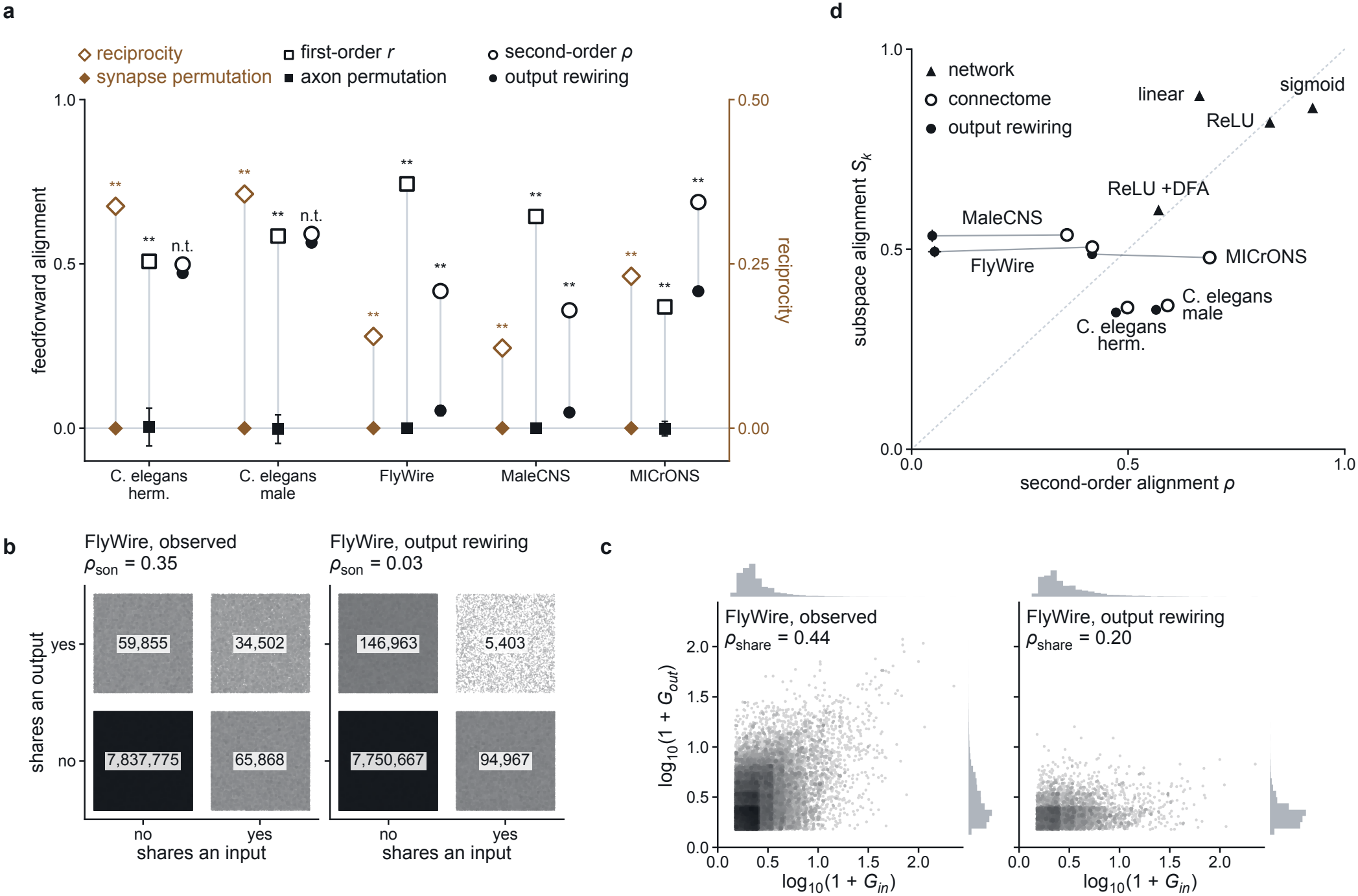
Feedforward alignment in connectomes. **a**. Feedforward alignment measurements in various connectomes with adjacency matrices. Baselines are represented with corresponding filled symbols. All baselines are mean ±s.d. over 200 randomization seeds. All measurements are significant (*p <* 0.01 ^∗∗^, details in Connectome analysis) except for *C. elegans*, the *ρ* of which was not tested against null (n.t.). **b**. Sharing or not alignment for FlyWire. *ρ*_son_ denotes the correlation coefficient of the 2 ×2 table. Left is observed, right is output rewiring baseline. **c**. Second-order alignment for pairs with both input and output sharing *ρ*_share_ on log-log scale for FlyWire. x-axis and y-axis bars are marginalized distributions of input and output similarities on log-scale. **d**. Second-order alignment versus subspace alignment for trained MLPs and measured connectomes.

Second-order alignment substantially exceeded the null baseline wherever outgoing connections could be rewired without affecting the configuration of incoming connections (Fig. 7a). In *C. elegans*, this was not the case. All neurons were included in the analysis, so most outgoing connections terminated within the analyzed population and could not be rewired without affecting incoming connections. Consequently, the observed and baseline *ρ* were nearly identical (Fig. 7a). In FlyWire and MaleCNS, by contrast, sampling a small subset of the full population left most outgoing connections targeting outside the sampled population. Consequently, their incoming connections were unaffected by output rewiring, yielding the observed *ρ* values far above baseline. Because connectivity in the fly connectomes is sparse, most neuron pairs share neither inputs nor outputs. We therefore examined two distinct aspects of second-order alignment: first, we asked whether neuron pairs sharing inputs are more likely to share outputs (Fig. 7b); second, among neuron pairs sharing both inputs and outputs, we examined the correlation between input and output similarity (Fig. 7c). In both aspects, the observed alignment was significantly stronger than the output-rewiring baselines. In the mouse visual cortex (MICrONS), where most outgoing connections were likewise free to rewire, observed *ρ* significantly exceeded the baseline (Fig. 7a). Notably, the output rewiring baseline itself exhibited substantial second-order alignment, arising from the combination of degree heterogeneity and first-order alignment.

Next, we compared the second-order alignment *ρ* with basis-invariant subspace alignment *S*_*k*_ for both connectomes and trained MLPs. Note that *S*_*k*_ compares the leading *k* principal connectivity axes and was therefore computed directly on the Gram matrices *G*_in_ and *G*_out_ (see Connectome analysis). We used *k* = 10 for trained MLPs (hidden layer 2) to match the rank of *W*_out_ (Fig. S5b). For each connectome, we chose the smallest *k* covering half of the trace of *G*_out_ (Fig. S5c). Across trained nonlinear MLPs, *ρ* and *S*_*k*_ fell near the diagonal (*ρ* ≈ *S*_*k*_, whereas the linear MLP showed *ρ < S*_*k*_; Fig. 7d). In connectomes, *S*_*k*_ always remained near the output rewiring baseline, suggesting that individual neurons’ degree profiles, which output rewiring preserves, largely governed the leading subspaces. Relative to *S*_*k*_, however, connectome second-order alignment split into two regimes that reflect whether diagonal or off-diagonal similarities dominate. In fly connectomes (FlyWire and MaleCNS), *ρ* rose well above the rewiring baseline but remained below *S*_*k*_ (*ρ < S*_*k*_), consistent with strong first-order alignment making *S*_*k*_ (which includes the diagonal) above *ρ* (which uses only off-diagonal entries). By contrast, in MICrONS and *C. elegans, ρ* exceeded *S*_*k*_: in these denser or more compact circuits, variance is heavily concentrated in off-diagonal pairwise similarities within a few dominant modes, making *ρ* larger than the unweighted average across all *k* modes in *S*_*k*_.

While feedforward alignment in MLPs emerged purely from learning, spatial organization is a major additional factor in biological connectomes: because neurons have limited spatial extent and distance-dependent connectivity [40], nearby pairs are naturally more likely to share both inputs and outputs. Indeed, prior studies have shown that the emergence of disynaptic motifs in cortical networks is closely tied to neuronal morphology [41, 42]. In the fly connectomes, we controlled for this spatial factor by restricting permutations and rewirings to occur within the same neuropil (see Connectome analysis). This spatial constraint had little effect on the baseline of reciprocity (Fig. S6a), which operates at the level of individual neuron pairs. By contrast, the baseline first-order alignment *r* increased to nearly half of the observed value, as visualized in scatter plots of input versus output degrees (Fig. S6a,b). For second-order alignment, the spatial constraint accounted for most of the gap between observed and baseline values (Fig. S6a,c), leaving a small but consistent residual in FlyWire and a negligible one in MaleCNS, where sharing-pair alignment no longer exceeded baseline (Table 3). In contrast, constraining by neurotransmitter identity had only minor effects on the null baselines (Fig. S6a).

Together, these analyses show that all available large-scale biological connectomes across invertebrates and mammals (*Drosophila* and mouse visual cortex) exhibit pervasive first- and second-order alignments alongside coordinated neuron-basis and population-subspace structure. In *Drosophila*, spatial compartmentalization into neuropils accounts for a large fraction of this alignment, leaving a smaller residual beyond anatomical proximity and neurotransmitter identity. Because static connectomes capture a wiring snapshot, these measurements alone cannot separate developmental wiring constraints from experience-dependent plasticity. Nevertheless, in light of our aligned-initialization results (Fig. 6), we suggest that spatially structured input–output alignment provides an anatomical scaffold that supports efficient signal flow and learning in biological neural networks.

## Discussion

To identify connectivity features tied to computation and learning rather than population dynamics alone, we tracked, perturbed, and initialized synaptic wiring in task-trained neural networks and compared the resulting structure with biological connectomes. We introduced *feedforward alignment* to quantify how closely neurons’ incoming and outgoing connectivity profiles match in the neuron basis at the individual (first-order, *r*) and pairwise (second-order, *ρ*) levels.

Across artificial neural networks, credit assignment reliably drives first- and second-order alignment in MLPs and channel-wise second-order alignment in deep convolutional networks, even without exact weight transport. Unlike basis-invariant mode alignment, this neuron-basis coordination tracks nonlinear task performance under hidden-layer rotations and, when imposed at initialization, prevents depth-dependent slowdowns in learning. Analyzing static connectomes across invertebrates and mammals revealed analogous input–output alignment, largely accounted for in *Drosophila* by neuropil compartmentalization. Together, our findings establish feedforward alignment as a general wiring principle for emergent structure in trained ANNs and anatomically scaffolded circuits in the brain.

### Computational and dynamical implications

Classical synfire-chain models [43] and theories of dynamical isometry [27] offer an intuitive view of why second-order alignment accelerates deep learning. In a synfire chain, convergent–divergent wiring allows correlated activity to propagate stably across stages rather than dispersing. Analogously, second-order alignment channels correlated inputs onto neurons with shared downstream projections, maintaining structured representations across layers. Simply boosting overall activation amplitude in unaligned networks (as in our activity-matched control; Fig. 6c–e) ensures that signals remain large enough to drive plasticity, but does not prevent pairwise signal and gradient correlations from dispersing across layers. By preserving pairwise input–output coordination across depth, aligned initialization counteracts this compounding dispersion and mitigates the shattered-gradients problem in deep nonlinear networks [36].

Furthermore, because elementwise nonlinearities break rotational symmetry in hidden layers, feedforward alignment captures functional degradation under basis rotations even when every basis-invariant mode alignment metric is held constant (Fig. 4). This basis sensitivity provides a structural perspective on functional stability during synaptic turnover and representational drift: in nonlinear circuits, preserving population-level connectivity subspaces alone is insufficient to maintain computation unless incoming and outgoing weight remodeling remains coordinated in the neuron basis.

Extending our framework from feedforward to recurrent networks links feedforward alignment directly to matrix normality. For a recurrent weight matrix *W*, the input and output similarity matrices correspond to *WW* ^⊤^ and *W* ^⊤^*W* . Increasing first- and second-order alignment drives *G*_in_ toward *G*_out_, moving the circuit toward normality (*WW* ^⊤^ = *W* ^⊤^*W*), where incoming and outgoing connectivity modes coincide. Conversely, breaking alignment (*G*_in_ ≠ *G*_out_) introduces non-normality, decoupling receiving and projecting modes to embed directional, functionally feedforward pathways within recurrent wiring [44]. Such non-normal structure enables transient balanced amplification [45, 46], as observed in cortical sensory responses [47], as well as sustaining memory traces without feedback [44, 48] and supporting optimal information loading into working memory [49]. Biological circuits may therefore balance both regimes: alignment stabilizes shared functional subspaces and signal flow, whereas selective alignment breaking drives transient amplification and spatiotemporal routing [50, 51].

### Origins and dynamics of alignment in biological circuits

In biological networks, feedforward alignment could emerge through local, biologically plausible credit-assignment rules without exact weight transport. In hierarchical predictive-coding and dendritic error-feedback models [52– 54], mismatches between top-down predictions and bottom-up sensory inputs generate local error signals analogous to backpropagated gradients (Fig. 3a,c). Neurons sharing similar bottom-up inputs co-activate across stimuli and undergo correlated Hebbian updates in their outgoing projections, while neurons receiving similar top-down error signals undergo correlated plasticity in their incoming synapses. Just as in direct feedback alignment (Fig. 3c), incoming weights align with the feedback pathway, and co-adaptation of reciprocal forward and top-down pathways naturally couples *G*_in_ and *G*_out_.

Nevertheless, feedforward alignment in static connectomes should not by itself be taken as evidence of error-driven learning, because developmental and architectural rules can generate substantial alignment before experience acts. Because dendritic and axonal arbors have finite spatial reach, neighboring neurons naturally tend to share both presynaptic partners and postsynaptic targets. As we have shown, restricting null rewirings to preserve neuropil compartmentalization accounted for most of the second-order alignment in *Drosophila* (Fig. S6). Clonal lineage [55], cell-type-specific partner preferences, and enriched local microcircuit motifs [30, 41] can further concentrate pairwise input–output sharing beyond spatial proximity alone. Crucially, even when established developmentally rather than learned, our initialization results (Fig. 6) indicate that such alignment provides a pre-configured anatomical scaffold that promotes coherent signal propagation and efficient learning.

Building on this anatomical scaffold, combining synaptic physiology with our training dynamics predicts a fast, *transient alignment* on behavioral timescales. Because static electron-microscopy (EM) reconstructions lack physiological efficacies, our connectome analyses focused on binary, unsigned adjacency matrices. In living circuits, however, heterogeneous synaptic strengths [30, 56], excitatory–inhibitory balance, trial-to-trial transmission variability [57, 58], short-term plasticity, and neuromodulation [59, 60] dynamically modulate the synaptic weights. Whereas anatomical wiring constrains which neuron pairs *can* share inputs and outputs over developmental timescales, effective weight-level alignment may form and reconfigure rapidly to route signals through task-relevant subpathways without anatomical rewiring. Mirroring the early surge observed during network training (Fig. 2b and Fig. 3b), we predict that effective alignment rises sharply during initial learning before behavioral performance saturates, and subsequently stabilizes or partially relaxes as higher-dimensional task refinements accumulate.

### Experimental strategies for measuring alignment

Testing whether experience reshapes alignment beyond developmental scaffolding requires comparing input–output similarity across individuals and stages of learning. Current EM connectomes provide complete pre- and postsynaptic access at synaptic resolution, but remain low-throughput static snapshots from one or a few individuals per species. Importantly, quantifying second-order alignment does not require reconstructing an entire brain: it depends only on pairwise input and output sharing, and estimates converge reliably at modest neuronal sample sizes (Fig. S5a). Transsynaptic viral tracing could therefore offer a higher-throughput alternative across learning stages, although standard protocols map only one direction at a time, retrograde inputs to projection-defined cells [61–63] or anterograde targets of input-defined cells [64], because viral toxicity and co-infection interference still limit joint input–output tracing in the same neurons.

Spatial and morphological constraints also suggest a scalable anatomical proxy. Given the strong influence of spatial organization and arbor geometry on disynaptic connectivity [41, 42] (Fig. S6), pairwise overlap of dendritic and axonal arbors can approximate incoming and outgoing connection similarity, respectively. Because light-microscopy reconstructions routinely capture full dendritic and axonal arbors of individual neurons at far higher throughput than EM [65, 66], comparing dendritic and axonal overlap across neuron pairs could provide a practical estimate of second-order alignment across brain regions, species, and developmental stages.

## Methods

### Training MLP

A fully connected network with two hidden layers was trained on MNIST dataset [67]. The dataset was split into 60,000 training and 10,000 test images as standard. Each 28 ×28 image was flattened to a vector *x* ∈ [0, 1]^784^ by dividing the 8-bit pixel intensities by 255. The normalized input was then fed to the network (Fig. 2a):

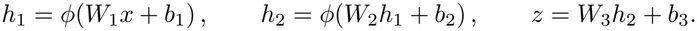

The activation function was rectified linear (ReLU) *ϕ*(*x*) = [*x*]_+_ applied elementwise. Without loss of generality, biases can be absorbed into weight matrices using expanded input, e.g., 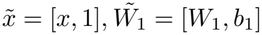. Therefore, all analysis uses this expanded form and omits the tilde for simplicity.

#### Initialization

Weights and biases were drawn independently from 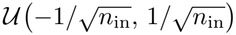, where *n*_in_ is the layer’s input size. The random seed was set immediately before the network was built, so each seed fixes the initial weights.

#### Optimization

The loss was the cross-entropy between the predicted class probabilities softmax(*z*) and the one-hot encoded labels, averaged over the minibatch:

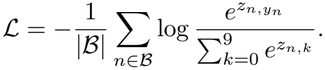

Adam optimizer [68] was used with parameters *η* = 5 ×10^−4^, *β*_1_ = 0.9, *β*_2_ = 0.999 and *ϵ* = 10^−8^. We used minibatches of 64 examples with random orders for each epoch. No weight decay, dropout, gradient clipping or learning-rate schedule was used. One seed set both the initialization and the order of minibatches.

Analyses of trained networks (Figs. 2 and 3c) used 20 epochs and ten seeds (0–9), with a checkpoint saved after every epoch. Test accuracy was measured on the full test set at every checkpoint. Training accuracy after epoch 0 is the running accuracy over the epoch’s minibatches. Networks trained on true labels reached 98.2% test accuracy at epoch 20 (mean over ten seeds).

### Random test of alignment

#### Cell permutation

Let 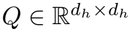 be a permutation matrix. A coupled permutation is defined by

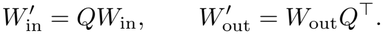

This cell permutation is simply re-indexing and leaves the network mapping untouched.

#### Axon permutation

Apply random permutation only to the output side (axons)

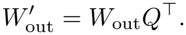

The input and output vectors associated with an index no longer correspond to the same neuron. This operation preserves pairwise similarities within each layer.

#### Synapse permutation

Let vec(·) denote vectorization and let Π be a permutation of all entries. Applying random permutation to the output side

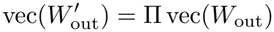

breaks all axonal relations.

#### Random pruning

Let *P* 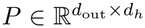 be a binary mask over *W*_out_. Synapses with mask 0 are ablated. This random pruning serves as a baseline comparison.

All random tests were parameterized by the percentage of the random subset of cells/axons/synapses for permutation or pruning.

### Derivation of plasticity induced alignment

Let *u*_*i*_ and *v*_*i*_ be the incoming and outgoing weight vectors of a hidden neuron *i* and write:

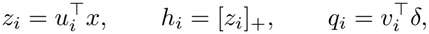

where *δ* is the gradient backpropagated from the next layer. Define

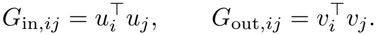

Assume ordinary Euclidean gradient flow with equal learning rates and no weight decay. Gradient descent updates the connections with dynamics:

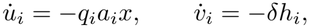

where *a*_*i*_ = 1 [*z*_*i*_ *>* 0] is the derivative of ReLU activation function.

Consequently, the input and output similarities follow:

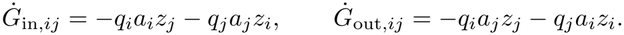

For the shared state when both neurons are active or inactive, the similarity updates will be identical. Only for the mixed state when one neuron is active and the other is inactive, the similarity updates are generally unequal, e.g., for *a*_*i*_ = 1, *a*_*j*_ = 0, 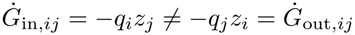. A compact exact statement is

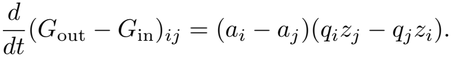

Setting *i* = *j* leads to balancedness for individual neurons [14]:

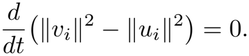

Setting activation to be identity (linear case) leads to conserved mismatch [69]:

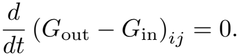

The similarity update can be expressed with components:

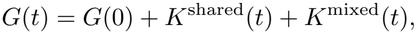

where *K*^shared^(*t*) and *K*^mixed^(*t*) denote the time integrals of the shared-state and mixed-state updates since initialization. In turn, the mismatch between input and output is:

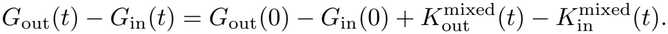

The shared contribution cancels, and second-order alignment emerges if the remaining two terms are relatively small. For weak initialization of connection weights at scale *O*(*ϵ*), the initial mismatch is small, *G*_out_(0) −*G*_in_(0) = *O*(*ϵ*^2^), hence will be overridden by the updates. The effect of mixed state on second-order alignment depends on whether the accumulated mismatch preserves or distorts the shared pattern of similarities across neuron pairs. We evaluated it empirically with Adam optimizer instead of plain gradient descent for MLPs as in the main text.

### Relation to four-node diamond motifs

Following the above notations, let 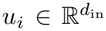 and 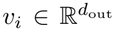 denote the input and output weight vectors of hidden neuron *i* (entries *u*_*ix*_ = (*W*_in_)_*ix*_ and *v*_*yi*_ = (*W*_out_)_*yi*_). A *four-node diamond motif* 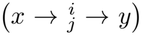 consists of a pair of distinct hidden neurons {*i, j*} (*i < j*) that share both a presynaptic source *x* and a postsynaptic target *y*, with motif weight *u*_*ix*_*u*_*jx*_*v*_*yi*_*v*_*yj*_.

Because *G*_in,*ij*_ = ∑_*x*_ *u*_*ix*_*u*_*jx*_ and *G*_out,*ij*_ = ∑_*y*_ *v*_*yi*_*v*_*yj*_, the product of off-diagonal similarities for pair {*i, j*} sums all diamond pathways passing through {*i, j*}, and summing over all *M* = *n*(*n*− 1)*/*2 unordered pairs gives the total weighted diamond-motif count:

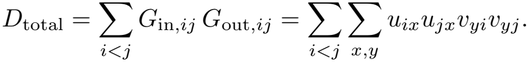

Let 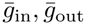 and *σ*_in_, *σ*_out_ be the means and population standard deviations of the off-diagonal entries {*G*_in,*ij*_}_*i<j*_ and {*G*_out,*ij*_}_*i<j*_. Second-order alignment *ρ* is then the centered, scale-invariant normalization of *D*_total_:

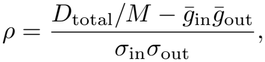

measuring the excess of four-node diamond motifs over the product of average divergent 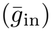 and convergent 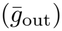 disynaptic sharing.

### Control experiments for plasticity mechanism

Each test investigates one ingredient of learning and leaves everything else as described in Training MLP. The random label control modifies the task structure. The random feedback control modifies the error propagation.

#### Random label control

The 60,000 training labels were permuted by a single random permutation drawn from the run’s seed (five in total), and the permutation was then held fixed. Since the task became much harder, the total number of training epochs was 100. By epoch 100, the networks had fitted 90.6% of the shuffled training labels. Test labels were left intact and test accuracy stayed at chance (10.3% at epoch 100). Each shuffled-label run was compared with a true-label run of the same seed (also trained for 100 epochs), which has the same initial weights and minibatch order.

Checkpoints were saved after every epoch up to epoch 5 and every second epoch after that, together with the untrained network (epoch 0). Feedforward alignment was measured at every checkpoint. The peak in Fig. 3b is the checkpoint at which the second-order alignment became highest.

The effective dimension of incoming connection update, Δ*W*_in_(*t*) = *W*_in_(*t*) −*W*_in_(0), was defined as the participation ratio ([29, 70]) of its squared singular values 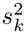,

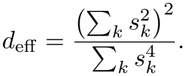

For instance, the value is 1 when the update lies along a single direction and 128 when it spreads evenly over every direction for hidden layer 2. Note that the effective dimension was undefined at epoch 0 and started from epoch 1.

#### Random feedback control

Backpropagation was replaced with direct feedback alignment (DFA, [23]), and the forward pass was untouched. Instead of propagating the error back through the transposed forward weights, DFA sends the output error directly to each hidden layer through a fixed random matrix. For a hidden layer *l*:

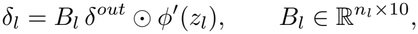

where *B*_*l*_ is randomly initialized and fixed, and *ϕ*^′^(*z*_*l*_) denotes the derivative of activation function. Everything else remained the same for weight updates as in Derivation of plasticity induced alignment. Following the similarity definition, the feedback similarity matrix is 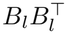.

The entries of each *B*_*l*_ were drawn independently from 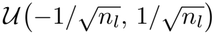, and kept fixed for the whole run. For each seed, the random feedback connections were redrawn. The scale of *B*_*l*_ had little effect on learning, because Adam optimizer rescaled each parameter’s update. Networks were trained for 20 epochs with 10 seeds, checkpointed at every epoch. Each DFA run started from the same initial weights and followed the same minibatch order as the corresponding backpropagation run. The networks reached 97.6% test accuracy (means over ten seeds) at epoch 20, against 98.2% for backpropagation.

### Alignment measurements

#### Activation functions

Three activation functions were compared:

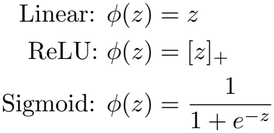

The three settings were otherwise identical regarding training.

#### Search *Q*

We parameterized

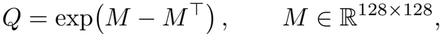

which is orthonormal for every *M* . This parameterization gives rise to random rotations that can be optimized with unconstrained *M* . Starting from *M* = 0 (*Q* = *I*), we ran 1200 steps of Adam (learning rate 0.02) maximizing *ρ* (*QG*_in_*Q*^⊤^, *QG*_out_*Q*^⊤^) over *M*, and a separate 1200 steps minimizing it, for 10 seeds. Along both directions, we recorded *ρ* and test accuracy.

#### Basis-invariant measurements

The three basis-invariant measurements of alignment listed in Table 1 deal with distinct aspects of input–output coordination.

**KA** [71, 72] is the cosine similarity between the two matrices flattened. It asks if two matrices have the same overall pattern. Agreement in a few dominant directions can produce high KA even when weaker directions disagree. **J** is the normalized Frobenius norm of the commutator. It asks whether the two matrices can be described using the same orthogonal directions. *J* = 0 when input and output similarities share a common orthonormal eigenbasis, regardless of corresponding eigenvalues.

**S**_**k**_ averages the squared cosines of the principal angles between the top-*k* subspaces. It tests whether the top-*k* subspaces of two matrices overlap. The chance level of *S*_*k*_ equals *k/n*, where *n* is the total dimension.

### Structural constraints

Everything was the same as Training MLP except with only 5 seeds (0–4) for each setting. The analysis was focused on second-order alignment of hidden layer 2.

#### Connection density

For connection density, each of the 128 units of *h*_2_ kept *M* of its 512 inputs from *h*_1_. We applied a fixed binary mask *C* ∈ {0, 1}^128×512^ with ∑_*i*_ *C*_*ji*_ = *M* for every unit *j* throughout the run:

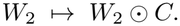

The *M* inputs of each unit were chosen uniformly without replacement at initialization, so the network was trained at that density and not pruned afterwards. We used *M* ∈ {4, 8, 12, 16, 24, 32, 48, 64, 96, 128, 192, 256, 384, 512 }, from sparse to dense.

#### Layer size

For layer size, we varied the width ratio *N*_1_*/N*_2_ in two ways: fixing the size of hidden layer 1 *N*_1_ = 512 while sweeping the size of hidden layer 2 *N*_2_ ∈ {16, 32, 64, 128, 256, 512, 1024, 2048}, and fixing *N*_2_ = 128 with *N*_1_ ∈ {64, 128, 256, 512, 1024}.

#### Pixel distribution

We remapped the non-zero pixel intensities to a log-normal distribution while preserving their rank order and mean. Let *F* be the empirical CDF of the non-zero intensities in the training set. Each non-zero intensity *g* ∈ {1, …, 255} was mapped to the log-normal quantile:

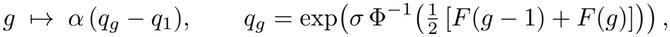

where Φ is the standard normal CDF and *α* restores the original mean non-zero intensity. Zero pixels remained zero. The map was applied to both training and test sets.

#### Weight distribution

Connection weights of every layer were drawn independently following log-normal distribution with random signs:

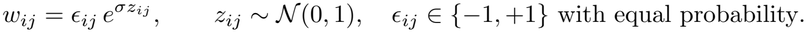

Each matrix was then rescaled to the standard deviation of the layer’s default initialization, e.g., 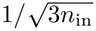 for default incoming connection matrix. This changed the shape of initial weight distribution without touching the scale.

#### Initialization scale

All connection weights follow the above log-normal distribution with *σ* = 2 and multiplied by a scaling factor *w*_*ij*_ ↦ *cw*_*ij*_, in the range *c* ∈ {1, 2, 4, 8}.

### CNN structure

We analyzed the ImageNet-1k-pretrained ResNet-50 v1.5 checkpoint `microsoft/resnet-50` from Hugging Face [33]. The network contains four stages with 3, 4, 6 and 3 bottleneck blocks, respectively. Each block has three convolutions, denoted conv1, conv2 and conv3, with kernel sizes 1 ×1, 3 ×3 and 1 ×1. The two hidden layers in each block were analyzed for feedforward alignment: the output channels of conv1, which feed into conv2, and the output channels of conv2, which feed into conv3. This gives 32 populations in total, distributed as 6, 8, 12 and 6 across the four stages. Each population contains *C*_*ℓ*_ = 64, 128, 256 or 512 channels, depending on the stage.

Consider two consecutive convolutional layers with weight tensors

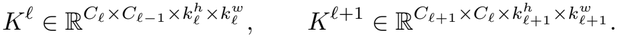

Entries giving inputs to channel *i* can be pooled and flattened into

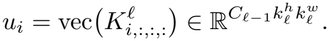

Stacking them row-wise gives 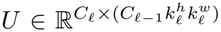, the unfolded weight matrix of layer *ℓ*. Similarly, entries sending outputs from channel *i* can be pooled and flattened as:

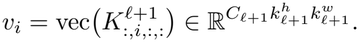

The batch-norm and ReLU between consecutive convolution layers were applied channel-wise. In turn, the non-linear activation function was just as in MLP. The BN changes the scale transmitted between layers [73]. Using the stored running statistics, its transformation of a pre-normalization activation *a*_*i*_ was

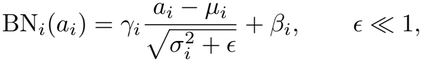

where *γ*_*i*_ and *β*_*i*_ are the learned scale and shift, and *µ*_*i*_ and 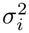 are the running mean and variance. For the inner product kernel, we simply included the magnitude of the intervening batch-normalization gain in the output vector:

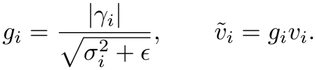

The incoming and outgoing Gram matrices were therefore

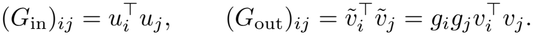

Replacing |*γ*_*i*_| by *γ*_*i*_ changed *ρ* by less than 10^−4^ in every population.

To test whether incoming and outgoing structure were aligned beyond chance, we shuffled the axons: the outgoing vectors were randomly reassigned to channels, 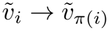, which kept both similarity structures intact and broke only their relative alignment. For each population, we recomputed *ρ* under *N* = 9,999 uniformly sampled random axon permutations and calculated the Monte Carlo two-sided *p*-value [74]:

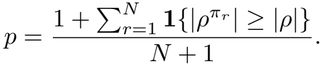

We adjusted the *p*-values using Holm’s method [75] across the 32 populations within each network. A population was classified as positively aligned when its Holm-adjusted *p*-value was below 0.01 and its observed *ρ* was positive.

A random initialization following the original work [76] was used to compare with the trained alignment. All shuffling and statistical tests were performed in exactly the same way as the trained network.

### Second-order aligned initialization

We first initialized the network randomly as described in Training MLP. We then imposed second-order alignment by processing the hidden layers from output to input. This order ensures that each population’s outgoing weights have been finalized before its incoming weights are constructed. The readout matrix was left unchanged.

For a hidden population with *n*_*h*_ neurons, let 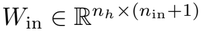 (extended by the bias column) and 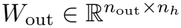 denote its incoming and outgoing weight matrices. We held the current *W*_out_ fixed and constructed the incoming connections:

1. Compute

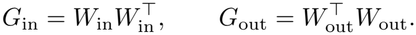

Define *D*_in_ as the diagonal matrix containing the diagonal elements of *G*_in_, and *O*_in_ and *O*_out_ as the respective similarity matrices with their diagonals set to zero.
2. Construct the target input similarity matrix

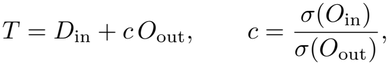

where *σ* is the standard deviation over off-diagonal elements. The diagonal preserves each neuron’s input vector norm, while the off-diagonal entries impose *ρ* = 1 and unchanged variance. Under the default initialization 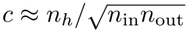, which ranged from 0.9 to 2.3 across layers and depth. In practice, *T* was positive definite with the chosen c.
3. Compute the Cholesky factorization *T* = *LL*^⊤^ and draw a random matrix 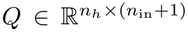 uniformly with orthonormal rows, *QQ*^⊤^ = *I*. Set

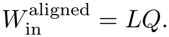

Consequently,

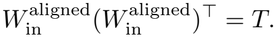

This construction requires *n*_*h*_ ≤ *n*_in_ + 1, as holds for our architectures.

Repeating this procedure backward through all hidden layers produced *ρ* = 1 and *r*≈ 0 at every hidden population. The construction preserved the default input row norms and layer Frobenius norms, but generally changed output column norms and singular values.

We constructed the permuted control by independently permuting the rows of each aligned connection matrix (except readout connections):

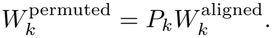

Row permutations preserved each matrix’s entries, collection of row norms and singular values. They also preserved output similarities:

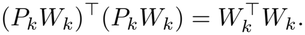

Thus, the permuted control led to randomized input–output coordination of pairwise similarity.

Finally, we constructed an activity-matched control from the permuted network. Using the first 2,000 MNIST training images, we processed hidden layers from input to output. At each layer, we measured the root mean square (RMS) of activation level and set

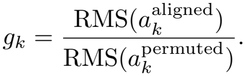

We then multiplied layer *k*’s weights and bias by *g*_*k*_. Because a positive scale commutes with the ReLU, this scaled the layer’s output by exactly *g*_*k*_, which at initialization is equivalent to the activation *g*_*k*_ ReLU(*x*). Each gain was computed after applying all preceding gains. This matched the scalar RMS activity of every layer on the calibration data without changing *ρ*. Processing layers in this order ensured that subsequent adjustments did not alter activation levels already matched in previous layers.

#### Network sizes

We tested networks with 2, 3, 4, 5 hidden layers on the effect of aligned initialization. Corresponding layer sizes were as below:

- 2 hidden layers: 512, 64
- 3 hidden layers: 512, 288, 64
- 4 hidden layers: 512, 363, 213, 64
- 5 hidden layers: 512, 400, 288, 176, 64

#### Training with plain SGD

Optimization on these networks used plain mini-batch SGD with learning rate *η* = 10^−3^, batch size 256, no momentum or weight decay. The progress was quantified by training step (number of batches) instead of epoch. To be consistent with [15], pixel values were normalized to [−1, 1].

#### Generalization performance

For the MNIST-trained network, we tested on two additional datasets for generalization performance. Training and preprocessing followed the same setting as above.

One is handwritten digits scanned from US Postal Service envelopes [37]. MNIST digits sit in a 20×20 box centered in a 28×28 frame, while USPS digits fill their 16×16 frame. So each image was resized bilinearly to 20×20 and padded by 4 pixels on each side to 28×28. Performance was directly checked on the 2,007 test images without any further training over the MNIST-trained networks.

Another one is FashionMNIST, Zalando product photos in 10 clothing classes [38], with 60,000 training and 10,000 test images, 28×28 size. MNIST-trained networks were frozen. Only a new readout layer (64 →10) was trained with the same plain SGD setting for 50 epochs. Then the network performance was checked on the 10,000 test images.

#### Statistical tests

We evaluated effects on learning speed and performance in networks with five hidden layers across 10 random seeds. Within each seed, the three initialization conditions were derived from the same random draw and trained using the same sequence of mini-batches. We therefore treated seeds as matched sets and analyzed within-seed differences.

For each outcome including steps to 90% test accuracy, final test accuracy, USPS accuracy, and FashionMNIST accuracy, we compared the aligned initialization separately with the permuted and activity-matched controls using two-sided Wilcoxon signed-rank tests [77]. For steps to threshold, we tested differences in log step counts, equivalent to training-time ratios. For performance, we tested paired accuracy differences. We adjusted the two *p*-values using Holm’s method [75], and denoted Holm-adjusted *p <* 0.01 by ^∗∗^.

### Connectome analysis

We analyzed the publicly available connectomes listed in Table 2.

**Table 2:** Connectomes analyzed.

|  |  | Neurons |  | Synapses |  | Connections<sup>a</sup> |  |
| Dataset | Source | release | used | release | filtered | release | filtered |
|---|---|---|---|---|---|---|---|
| *C. elegans* herm.<sup>b</sup> | [17] | 302 | 302 | 28,113 | 28,113 | 4,879 | 4,879 |
| *C. elegans* male<sup>b</sup> | [17] | 396 | 381 | 45,959 | 45,959 | 5,306 | 5,306 |
| FlyWire<sup>c</sup> | v783, [18] | 139,255 | 139,255 | 54,492,922 | 34,153,566 | 15,091,983 | 2,700,513 |
| MaleCNS<sup>c</sup> | v1.0, [19] | 164,587 | 164,587 | 124,025,046 | 70,694,761 | 25,563,197 | 3,140,698 |
| MICrONS<sup>d</sup> | v1507, [20] | 82,008 | 2,088 | 9,429,282 | 9,429,282 | 7,917,500 | 7,917,500 |

<sup>a</sup> Number of connections (nonzero entries of adjacency matrix). <sup>b</sup> Chemical synapses only. Male: 15 of the 396 neurons have no chemical synapse in the edge list. <sup>c</sup> FlyWire synapses are filtered as a pair of neurons with at least 5 contacts had a valid connection to get rid of false positives following the common protocol [18]. Similarly for MaleCNS (threshold 9) to keep the average number of connections for individual neurons around the same as FlyWire (FlyWire 19.4 and MaleCNS 19.1). <sup>d</sup> Release neurons, cells whose nucleus is classified as a neuron; used, cells with both axon and dendrite proofread.

Each connectome was transformed to a directed graph with adjacency *A*∈ {0, 1} ^*n*×*n*^, where *A*_*ij*_ = 1 if neuron *j* made at least one valid connection to neuron *i*. For MICrONS, alignment analysis focused on the 2,088 neurons with both axons and dendrites proofread (Table 2).

*Reciprocity* was defined as the Pearson correlation between off-diagonal elements of *A* and *A*^⊤^:

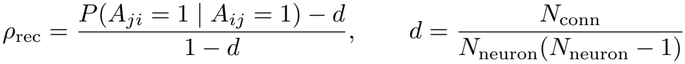

where *d* denotes the connection density.

Similarities were calculated in a similar way as MLP for input (*A*_in_) and output (*A*_out_) adjacency matrices:

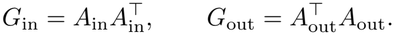

First-order and second-order alignment were calculated on these similarity matrices but on a log-log scale:

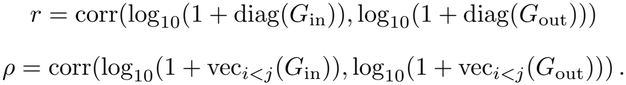

The reason for choosing log-scale is that the similarity distribution was strongly heavy-tailed, where the raw-scale would only tell if a pair of neurons share an input/output or not.

Because sparse connectomes contain many neuron pairs sharing neither inputs nor outputs, we decomposed second-order alignment in the fly connectomes into two complementary components (Fig. 7b,c). First, to test whether sharing at least one input increases the likelihood of sharing at least one output, we defined binary sharing alignment across all unordered neuron pairs *i < j* as

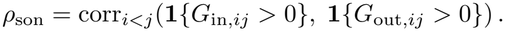

Second, restricting to the subset of doubly sharing pairs *S* = {(*i, j*) : *i < j, G*_in,*ij*_ *>* 0, *G*_out,*ij*_ *>* 0 }, we measured the log-scale quantitative correlation among sharing pairs as

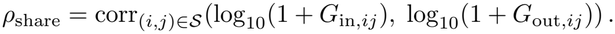

The number of neurons differs a lot between connectomes. Therefore, when calculating the off-diagonal similarities for second-order alignment, we used 25 disjoint 4,000-cell samples for the fly connectomes (FlyWire and MaleCNS) and full populations for *C. elegans* and MICrONS. For any analyzed subset *S* (the 2,088 proofread neurons in MICrONS or each 4,000-cell sample in FlyWire and MaleCNS), *A*_in_ = *A*_*S*,:_ and *A*_out_ = *A*_:,*S*_ retained connections from and to all neurons in the full dataset to form the |*S*|× |*S*| similarity matrices *G*_in_ and *G*_out_. Increased sampling size mostly reduced the variance but not the mean second-order alignment for both observed and output rewiring baseline (Fig. S5a).

#### Connectome baselines

The baselines for reciprocity and first-order alignment were synapse permutation and axon permutation as described in Random test of alignment. For second-order alignment, we independently permuted the entries of each neuron’s output vector, rather than pooling entries across neurons:

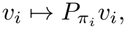

where 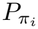 is an independently sampled permutation matrix for neuron *i*, acting on the entries eligible for rewiring. An entry is eligible when the postsynaptic neuron is outside the selected population. We called this output-rewiring baseline.

For reciprocity and first-order alignment, each full connectome provided one observed statistic. We compared this statistic with its Monte Carlo null distribution, generated from *B* = 200 independent random permutations of the same adjacency matrix under the corresponding baseline. Denoting the observed statistic by *ρ*^obs^ and the baseline statistics by *ρ*^(1)^, …, *ρ*^(*B*)^, we calculated the two-sided Monte Carlo *p*-value [74]:

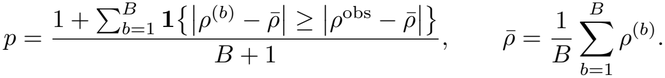

The smallest attainable *p*-value was 1*/*(*B* + 1) = 1*/*201≈0.005. With 200 random nulls, the attainable significance level was *p <* 0.01 denoted by ^∗∗^.

Second-order alignment in MICrONS was tested using the same Monte Carlo procedure with the output-rewiring baseline. For *C. elegans*, only approximately 24% of outgoing connections could be rewired without altering the incoming connections, so second-order alignment was not tested against the baseline (n.t.). Those connections target muscles, glia and end organs. For MICrONS, most outgoing connections did not target the small proofread population, hence 89% were eligible for rewiring.

For second-order alignment in FlyWire and MaleCNS, we drew 25 disjoint 4,000-cell samples (leaving ∼97% of each sample’s outgoing connections eligible for rewiring, as most targets lie outside the sample) and tested each sample against 200 independent rewirings using the same two-sided Monte Carlo procedure. Conditions in which all 25/25 samples passed *p <* 0.01 are labeled ^∗∗^ in Fig. 7 and Fig. S6; otherwise, the observed alignment was considered insignificant (n.s.). Because alignment measurements are Pearson correlations, we quantified effect sizes using Cohen’s *q* = atanh(*ρ*_obs_) − atanh 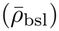 between observed and baseline alignment [78] (Table 3).

**Table 3:** Second-order alignment tests and effect sizes (Cohen’s *q*) for fly connectomes.

|  |  | All pairs, *ρ* (Fig. 7a, S6a) |  |  | Sharing pairs, *ρ*<sub>share</sub> (Fig. 7c, S6c) |  |  |
| Connectome | Condition | Value | *q* (min, max) | Pass | Value | *q* (min, max) | Pass |
|---|---|---|---|---|---|---|---|
| FlyWire | observed | 0.417 |  |  | 0.406 |  |  |
|  | output rewiring | 0.052 | 0.39 (0.35, 0.42) | 25/25 | 0.222 | 0.21 (0.13, 0.27) | 25/25 |
|  | + neurotransmitter | 0.091 | 0.35 (0.32, 0.37) | 25/25 | 0.100 | 0.33 (0.22, 0.43) | 25/25 |
|  | + neuropil | 0.305 | 0.13 (0.11, 0.14) | 25/25 | 0.284 | 0.14 (0.09, 0.18) | 25/25 |
|  | + both | 0.335 | 0.10 (0.08, 0.11) | 25/25 | 0.303 | 0.12 (0.08, 0.15) | 25/25 |
| MaleCNS | observed | 0.359 |  |  | 0.361 |  |  |
|  | output rewiring | 0.048 | 0.33 (0.30, 0.35) | 25/25 | 0.183 | 0.19 (0.12, 0.27) | 25/25 |
|  | + neurotransmitter | 0.099 | 0.28 (0.26, 0.30) | 25/25 | 0.132 | 0.25 (0.19, 0.34) | 25/25 |
|  | + neuropil | 0.295 | 0.07 (0.06, 0.08) | 25/25 | 0.354 | 0.01 (−0.02, 0.04) | 13/25 (10↑ 3↓) |
|  | + both | 0.324 | 0.04 (0.02, 0.05) | 25/25 | 0.373 | −0.01 (−0.04, 0.01) | 11/25 (0↑ 11↓) |

Values are means across 25 disjoint samples (each sample’s baseline is the mean of 200 independent rewirings); *q* shows the mean and (min, max) across samples (reference magnitudes: 0.1 small, 0.3 medium, 0.5 large). ‘Pass’ gives the number of samples with two-sided Monte Carlo *p* < 0.01, split into above (↑) and below (↓) baseline when < 25/25.

#### Subspace alignment

To complement feedforward alignment with a basis-invariant comparison, we measured the overlap between the leading eigenspaces of the input and output similarity matrices. Let *n* = |*S*| denote the number of neurons in the analyzed population. Because these matrices are symmetric and positive semidefinite, we can write their singular value decompositions in the form of eigendecompositions:

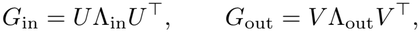

where *U, V* ∈ ℝ^*n*×*n*^ are orthogonal matrices whose columns are eigenvectors, and Λ_in_ and Λ_out_ are diagonal matrices containing the corresponding nonnegative eigenvalues, ordered from largest to smallest. Each eigenvector describes a pattern across the population, and its eigenvalue quantifies that pattern’s contribution to the similarity matrix. Note that subspace alignment was measured directly on *G*_in_, *G*_out_ rather than the log-log scale for second-order alignment. Applying the log-scale would destroy the Gram factorization and positive semidefiniteness, so its eigenvectors would no longer correspond to principal axes of connectivity.

We retained the first *k* columns, *U*_*k*_ = [*u*_1_, …, *u*_*k*_] and *V*_*k*_ = [*v*_1_, …, *v*_*k*_], which span the leading input and output eigenspaces. We then computed their overlap as

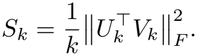

It ignores eigenvalue magnitudes within the selected subspaces and is invariant both to the orthonormal bases used to represent them and to a common orthogonal change of population coordinates applied to both similarity matrices. The overlap lies between zero and one, with *S*_*k*_ = 1 when the subspaces coincide and *S*_*k*_ = 0 when they are orthogonal. For two independent, uniformly random *k*-dimensional subspaces of ℝ^*n*^, E[*S*_*k*_] = *k/n*.

For MLPs, we used *k* = 10, matching the dimensionality of the readout (Fig. S5b). For each connectome, we selected the smallest *k* for which the leading eigenvalues of the observed *G*_out_ accounted for at least half of its trace:

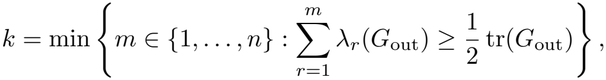

where *λ*_*r*_(*G*_out_) denotes the *r*-th largest eigenvalue. We used this same *k* for both similarity matrices (Fig. S5c).

#### Spatial and neurotransmitter controls

To test how much alignment in the fly connectomes (FlyWire and MaleCNS) arises from anatomical localization or cell-type identity, we introduced cell-level spatial and neurotransmitter constraints into the baselines (Fig. S6). All labels were derived from cell anatomy or synapse-image predictions.

For spatial labels, we counted all synaptic contacts (before edge thresholding) per neuropil, keeping left and right hemispheres separate across the standard neuropil regions (77 in FlyWire; 105 in MaleCNS [79]). Because dendrites and axons frequently occupy different regions (40% of cells in FlyWire; 38% in MaleCNS), each neuron was assigned an *input neuropil* and an *output neuropil* based on where it received or sent the plurality of its synapses (median fraction 82–86% across both datasets). For neurotransmitter labels, we used synapse-image predictions [39], treating unclear predictions as unlabeled (99.6% of FlyWire and 91.3% of MaleCNS cells labeled).

We evaluated three constrained baselines: neuropil, neurotransmitter, and both combined (neuropil ×neurotransmitter). The constraints were applied on each random sample when generating baselines:

- **Reciprocity**. Edges of the full thresholded graph were rewired within *edge blocks* defined by both endpoints: endpoint neuropil, endpoint transmitters, or both combined. Within each block, targets were randomly reassigned among sources while resolving self-loops and duplicate edges by within-block swaps, preserving each neuron’s degree and block connectivity.
- **First-order alignment**. Axons were permuted within *cell strata* defined by each neuron’s output neuropil, neurotransmitter, or both, keeping in-degrees fixed while reassigning out-degrees within each stratum.
- **Second-order alignment**. Using the same 25 disjoint samples of 4,000 neurons as in Fig. 7a, all edges targeting sampled neurons (including intra-sample edges) were held fixed so *G*_in_ remained unchanged. Only outgoing edges from sampled neurons to non-sampled targets were rewired using the same edge-block procedure.

Unlabeled cells (for axon permutation) and edges with an unlabeled endpoint (for rewiring) were kept fixed, making all constrained baselines conservative. Statistical significance was assessed using the same two-sided Monte Carlo procedures (on the full graph for reciprocity and *r*, and across the 25 disjoint samples for *ρ*) as in the unconstrained analysis.

## Data and code availability

All code for training, analysis and visualization, together with the processed alignment results from which every figure is drawn, is publicly available on GitHub at https://github.com/weirdoglh/FeedforwardAlignment. The trained networks and the preprocessed connectomes can be regenerated with this code from the public datasets. All original datasets, pretrained model weights, and biological connectomes analyzed in this study are publicly available from their original sources:

- **Machine learning benchmarks and pretrained CNN:** MNIST [67], FashionMNIST [38], and USPS [37] were accessed via `torchvision.datasets`. ImageNet-1k [34] pretrained ResNet-50 v1.5 weights [33] were obtained from Hugging Face (`microsoft/resnet-50`, https://huggingface.co/microsoft/resnet-50).
- ***C. elegans* connectomes:** Adult hermaphrodite and male chemical-synapse connectomes [17] (Supplementary Information 5, https://doi.org/10.1038/s41586-019-1352-7) were accessed via OpenWorm ConnectomeToolbox (https://github.com/openworm/ConnectomeToolbox).
- **Adult female *Drosophila* brain connectome (FlyWire v783):** Proofread connectivity [18] was obtained from Zenodo (https://doi.org/10.5281/zenodo.10676866), and neurotransmitter annotations (v3.1.0) [39, 80] from https://github.com/flyconnectome/flywire_annotations.
- **Adult male *Drosophila* CNS connectome (MaleCNS v1.0):** Connectivity, neuropil, and neurotransmitter tables [19] were obtained from the v1.0 flat-connectome release (https://male-cns.janelia.org/download/).
- **Mouse visual cortex connectome (MICrONS v1507):** Connectivity and proofreading tables [20] were obtained from the `minnie65` v1507 static release (https://www.microns-explorer.org; https://storage.googleapis.com/mat_dbs/public/minnie65_phase3_v1/v1507/).

## Use of large language models

Large language models were used during the preparation of this study. Claude (Anthropic) assisted with coding for simulations, data analysis, and visualization, and Gemini (Google) assisted with language editing and text organization. The generated code was verified by Lihao Guo, and all quantitative results and the final manuscript text were independently verified by the authors, who take full responsibility for the content of the work.

## Supplementary Information

**Figure S1:**
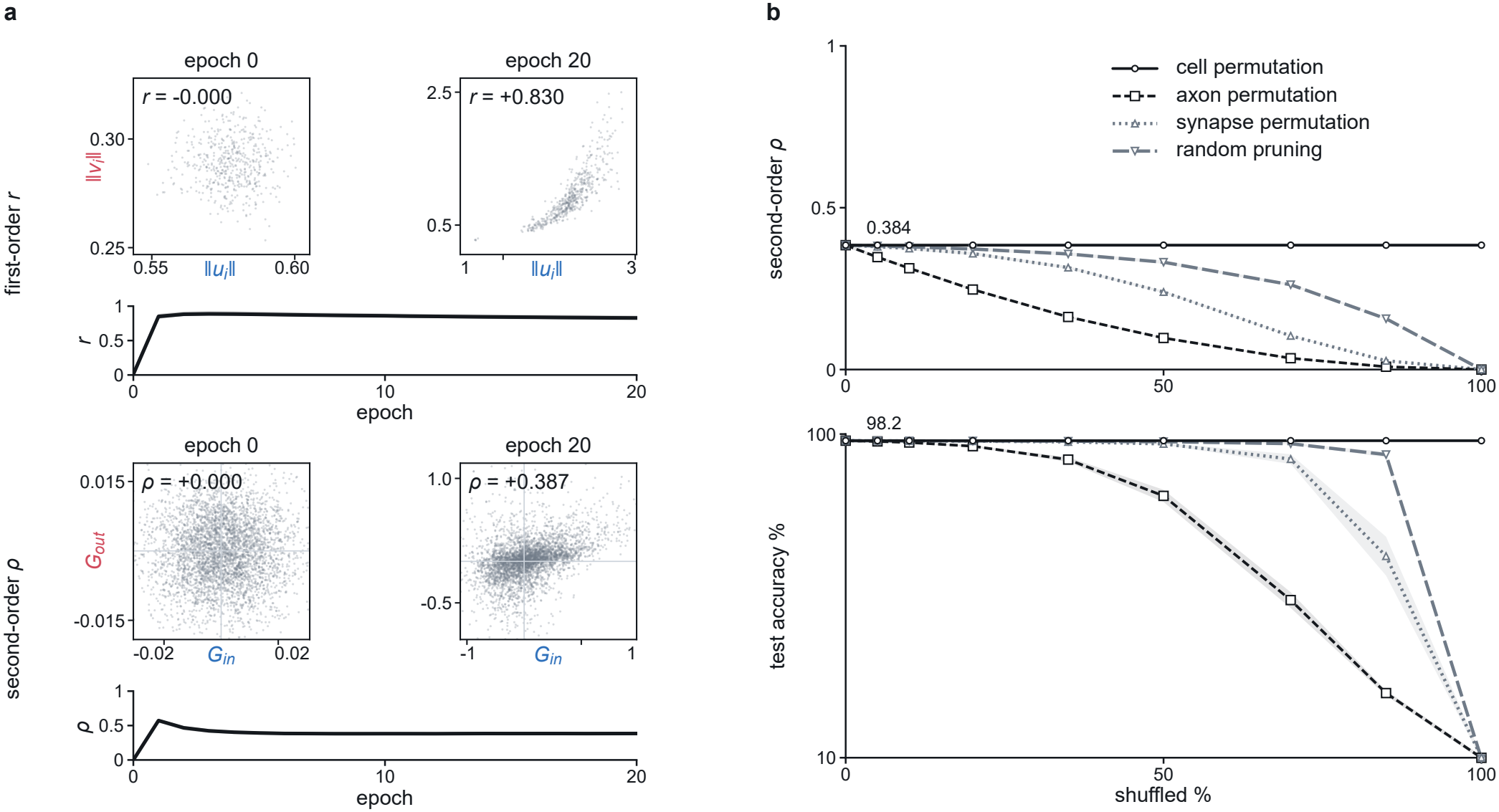
Feedforward alignment of hidden layer 1. **a**. Upper: scatter plots show first-order alignment for hidden layer 1 (512 units) before training (random initialization) and after training for one seed. Line plot shows how *r* changes with training (10 seeds; mean ±s.d.). Lower: same arrangement but for second-order alignment. **b**. Shuffle tests on the feedforward alignment of hidden layer 1 (10 seeds; mean ± s.d.). Upper is the second-order alignment across levels of shuffling, and lower is the test accuracy.

**Figure S2:**
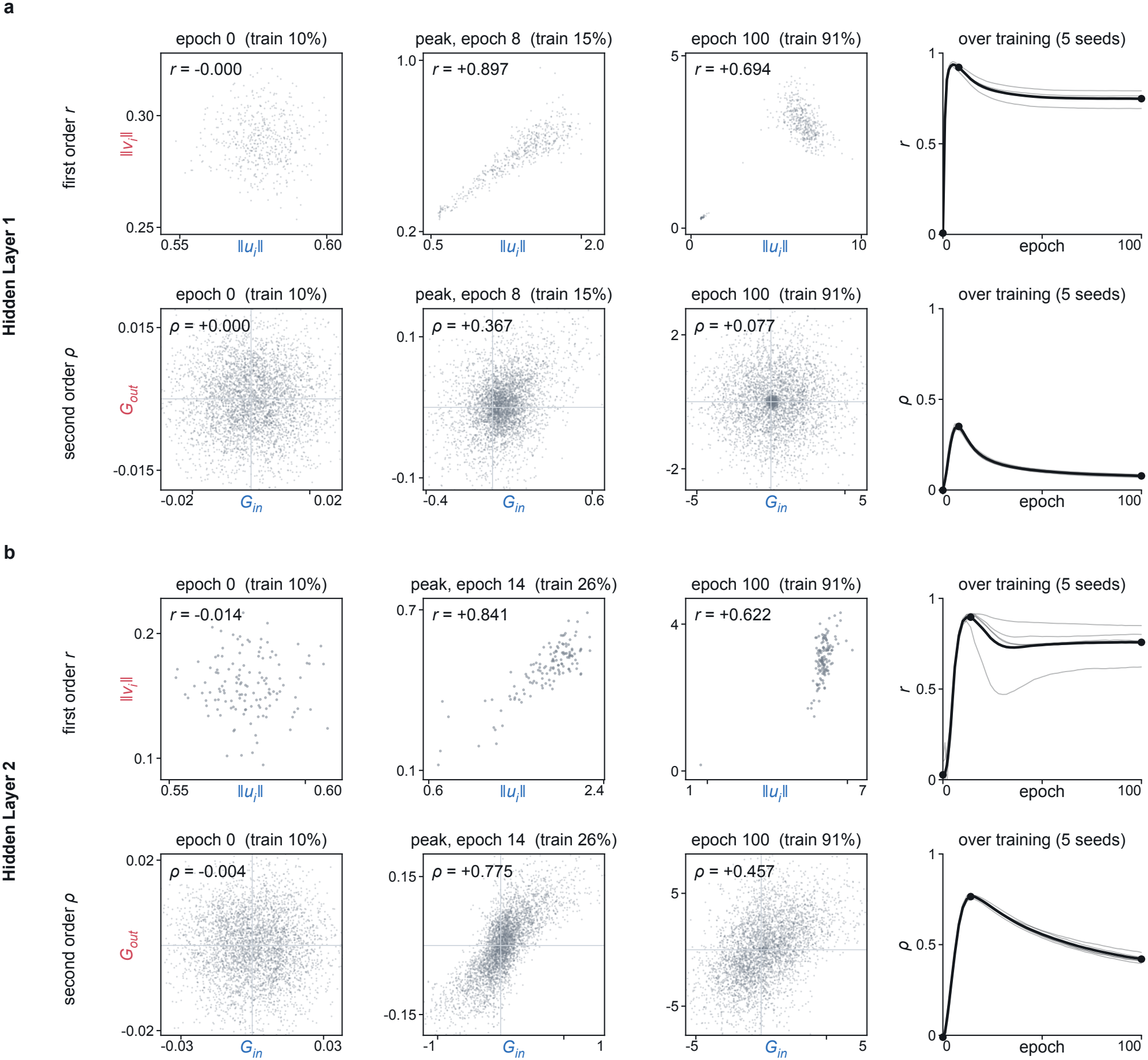
Random label control experiment. **a**. Upper: first-order alignment for hidden layer 1 (512 units) before training, at peak alignment, and after training for an example seed. Line plot shows first-order alignment against training epochs with three black dots highlighting the three chosen epoch timesteps. Lower: same arrangement but for second-order alignment. **b**. Same arrangement as panel **a**, but for hidden layer 2 (128 units).

**Figure S3:**
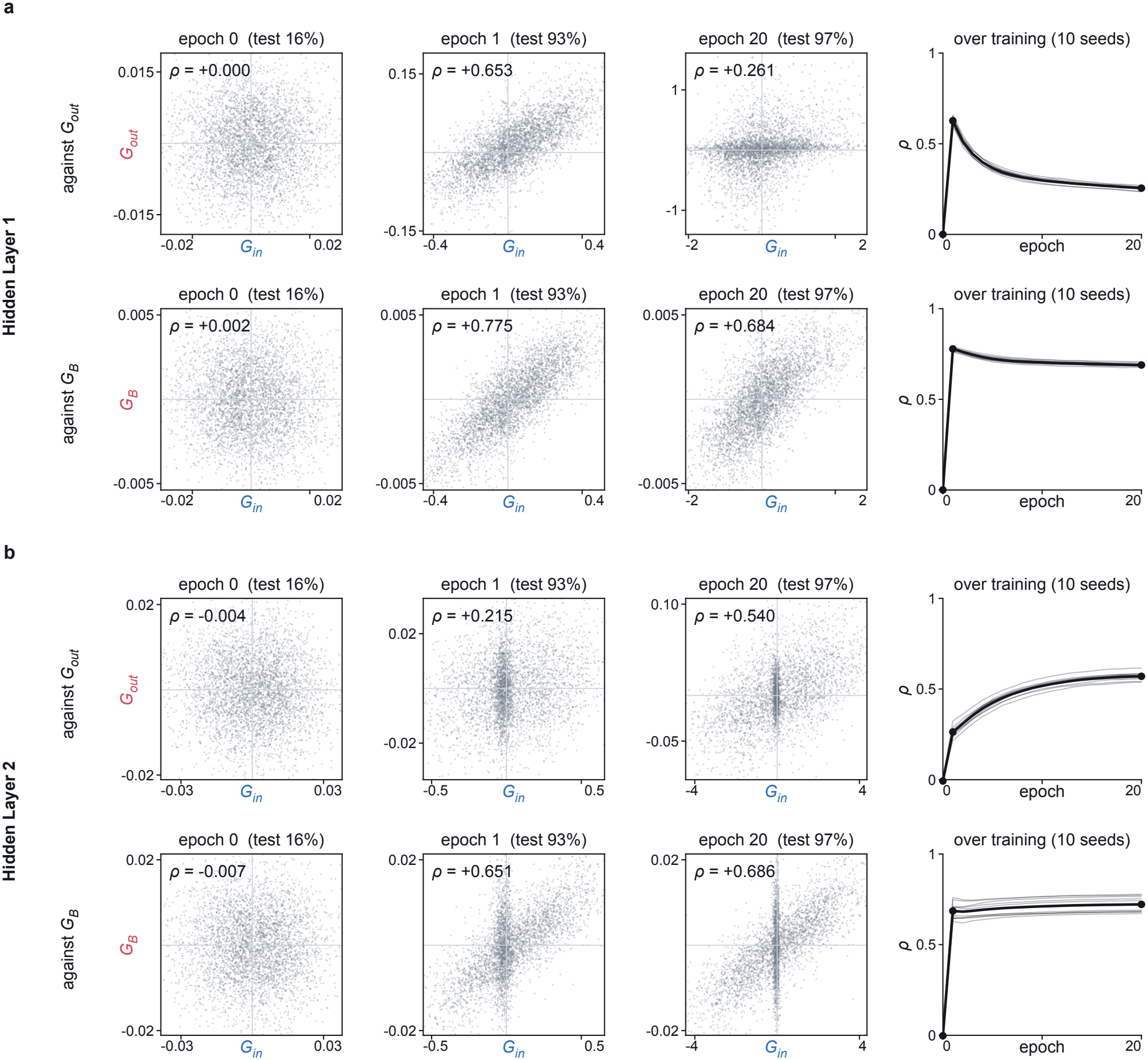
Random feedback control experiment. **a**. Upper: second-order alignment between incoming and outgoing connections for hidden layer 1 (512 units) before training, at epoch 1, and after training for one seed. Line plot shows alignment against training epochs. Lower: same arrangement but for second-order alignment between incoming and feedback connections. **b**. Same arrangement as panel **a**, but for hidden layer 2 (128 units).

**Figure S4:**
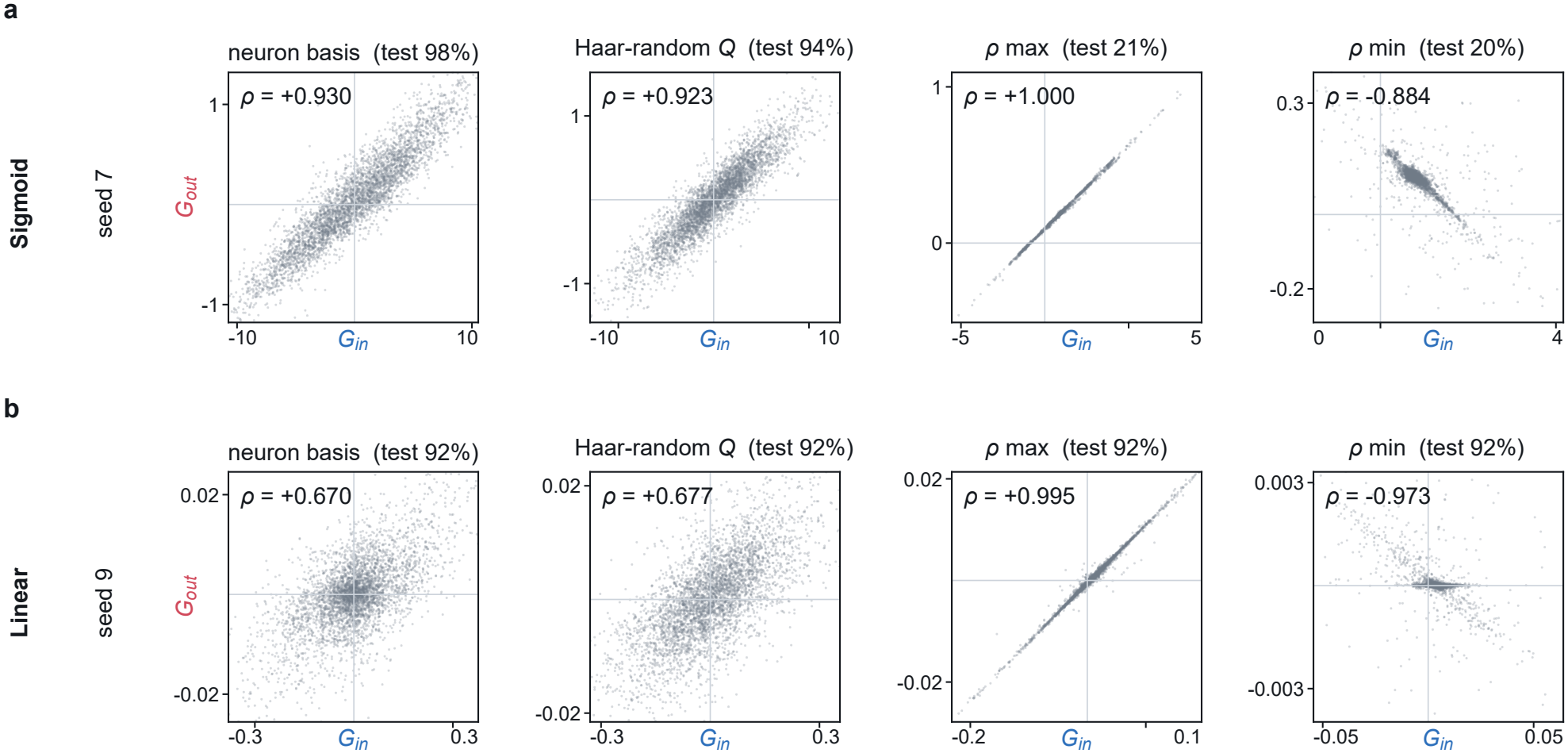
Common basis change of feedforward alignment. **a**. Example of second-order alignment with common basis change for sigmoid activation function. Left shows the original trained network in the neuron basis, the remaining columns correspond to orthonormal basis change *Q*: Haar-random rotation, maximizing *ρ*, and minimizing *ρ*. Test accuracy is labeled above. **b**. Same as **a** for linear networks.

**Figure S5:**
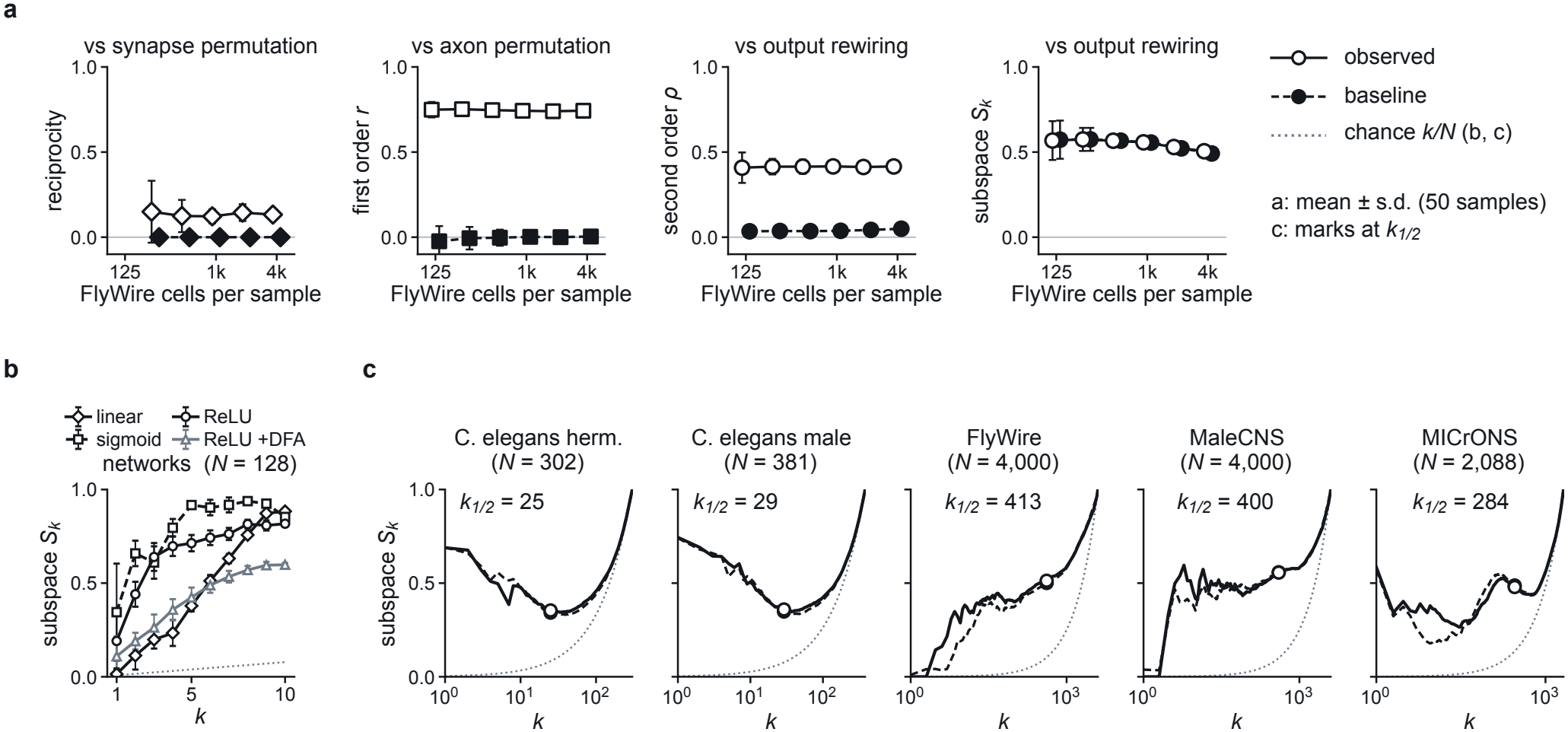
Sample size and subspace alignment. **a**. Alignment against the sample size for FlyWire connectome (all for 50 random seeds ± s.d. for corresponding sample size). Subspace alignment *S*_*k*_ denotes the alignment between the top-*k* subspaces of incoming connections and outgoing connections, where *k* is chosen as covering half the trace of outgoing connections as in **c. b**. Subspace alignment against *k* for MLPs. **c**. Subspace alignment against *k* for the five connectomes. Solid line for observed, dashed line for output rewiring baseline, dotted line for chance level. Highlighted points are *k* values that cover half the trace of outgoing connections.

**Figure S6:**
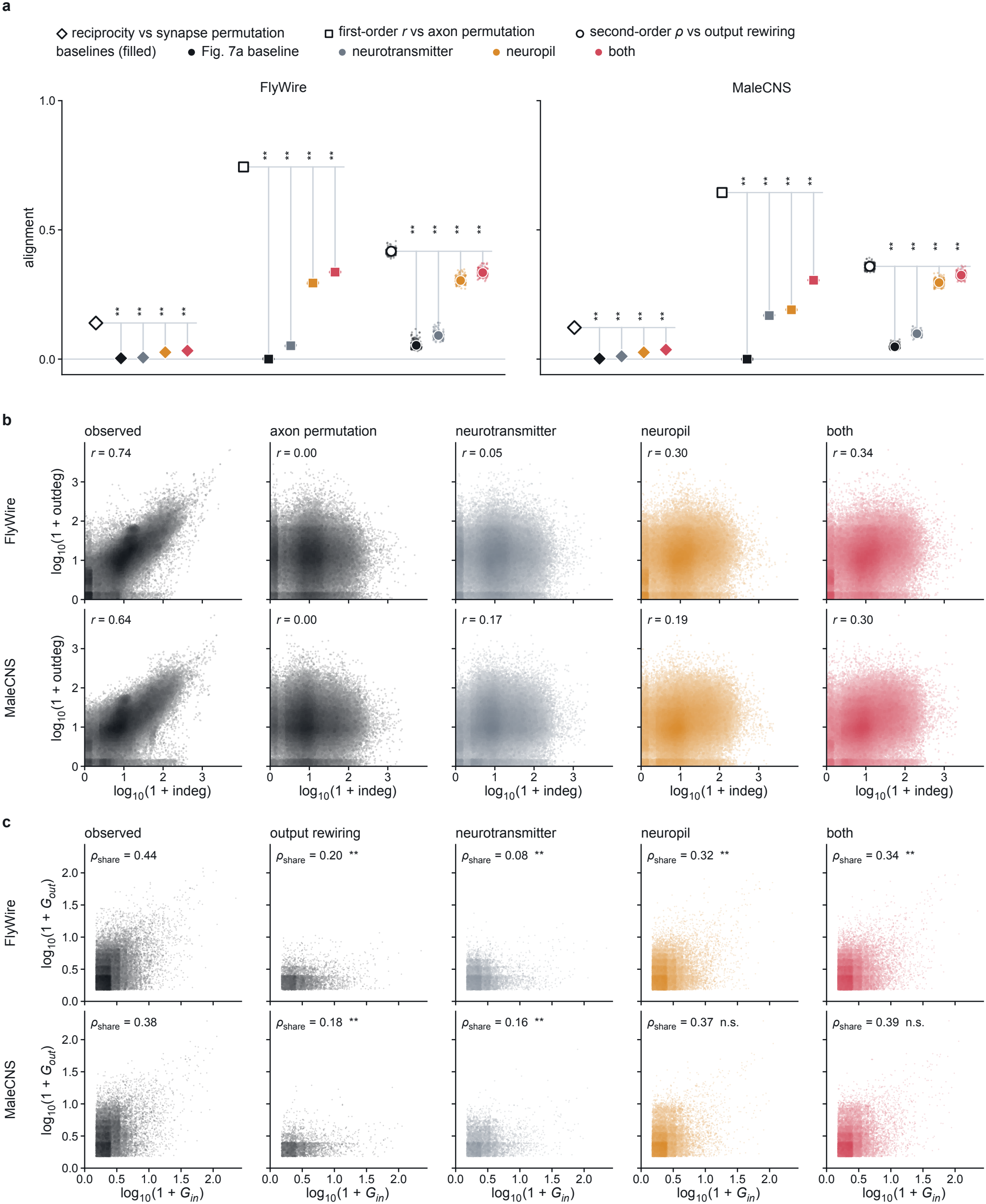
Spatial and transmitter constraint on alignment. **a**, Observation versus baseline alignment, including reciprocity, first-order and second-order alignment. The black filled baselines are the same as Fig. 7. Gray, orange, and red represent additional constraints for corresponding baselines regarding neurotransmitter type, neuropil location, or both (see Connectome analysis for details and statistical tests). **b**, Example scatter plots of first-order alignment. From left to right are observed, axon permutation, and the three constrained baselines over axon permutation. **c**, Example scatter plots of second-order alignment for pairs with sharing. From left to right are observed, output rewiring, and the three constrained baselines over output rewiring. The significance ^∗∗^ is over all 25 disjoint samples.

